# Disentangling the relationship between microbial taxonomic and functional succession in an 87-year post-fire forest chronosequence

**DOI:** 10.64898/2026.12.10.772960

**Authors:** Gwendolyn T. Pipes, Zachary B. Freedman

## Abstract

Secondary forest succession can alter plant carbon (C) inputs and soil microbial communities, although whether and how microbial compositional and microbial functional succession are coupled across secondary succession remains unclear. Utilizing an 87-year pseudo-chronosequence in northern Michigan, USA, we quantified plant inputs (particulate organic matter [POM] C and nitrogen [N]), microbial community composition (bacterial and fungal), and microbial C-cycling functions (carbon use efficiency [CUE], substrate-induced respiration [SIR], and extracellular enzyme activity) to test (i) how plant inputs change across succession, (ii) whether microbial taxonomic succession parallels plant carbon inputs, and (iii) the nature and strength of the relationship between microbial functions related to C turnover and microbial community composition throughout succession and as plant inputs change. POM-C increased 168% across succession, while POM-C:N only varied during mid-succession. In the organic horizon, bacterial and fungal communities varied with stand age. Additionally, CUE and SIR increased from early to mid-succession before declining in late succession, whereas β-Glucosidase (BG) activity more than doubled across succession, indicating a shift from growth yield toward resource acquisition as plant inputs accumulated. Microbial composition alone did not predict function. Instead, specific microbial compositional and functional relationships changed with stand age for both bacteria and fungi. In early succession, SIR and BG exhibited a positive relationship with the bacterial classes Acidobacteriae and Verrucomicrobiae and a negative relationship with Alphaproteobacteria. In contrast, in mid- to late succession, these functions were associated positively with the fungal class Leotiomycetes and negatively with members of the Agaricomycetes. Thus, as stands matured, microbial taxon-function relationships shifted from bacterial to fungal dominance, suggesting that the functional consequences to changes in microbial community depend on resource context. These findings also suggest that integrating microbial life-history strategies with plant litter inputs and taxonomy may improve predictions of soil C cycling during forest recovery.

## Introduction

During secondary succession, or when ecosystems recover following a disturbance, both plant and microbial communities change in composition over time. In forests, disturbance-driven changes in vegetation composition, plant-derived carbon inputs, soil properties, and resource availability can collectively can influence the trajectory of microbial community assembly during recovery. Across secondary forest succession, taxonomic succession has been well characterized, as soil and litter microbial community composition shift during recovery following disturbance (Fierer et al., 2010; Baldrian et al., 2012; Shade et al., 2013; Harantová et al., 2017). For example, fungal richness declines over succession as plant inputs become more heterogeneous, reducing the number of ecological niches that need to be filled by saprotrophic fungi (Cline and Zak, 2015; Purahong et al., 2016). In contrast, microbial functional succession is less well understood (Bittleston et al., 2021). Because the strength of the association between microbial composition and function is often context-dependent (Bittleston, 2024), it remains unclear whether and how microbial community composition and microbial function may be related over secondary succession. Understanding this relationship is important because it can reveal how changes in microbial community composition relate to the recovery of belowground ecosystem processes, including organic matter decomposition and nutrient cycling, after a disturbance.

Forests early in secondary succession tend to have high inputs of relatively chemically labile, low C:N litter (White et al., 1988; Young et al., 2024), supporting fast-growing microbial taxa (e.g., Firmicutes, Ascomycota; Fierer *et al*. 2007; Yan *et al*. 2020) that rapidly assimilate bioavailable carbon (Zhou et al., 2017). These fast-growing microbial communities are also known as copiotrophs, or organisms that preferentially consume labile soil C and whose growth rates are high when resources are abundant (Fierer et al., 2007). As forest soil community assembly develops through secondary succession, forests mature, increasing collective biomass and leading to an accumulation of relatively structurally complex, lignin- and cellulose-rich litter (Knops and Tilman, 2000; Cortez et al., 2007; Nash et al., 2024). These inputs are thought to favor slower-growing, oligotrophic taxa (e.g., Acidobacteriae, Verrucomicrobiae; Kuramae *et al*. 2010) that are more adapted to decomposing recalcitrant substrates (Cline and Zak, 2015; Freedman and Zak, 2015). Thus, it is plausible that changes in litter input complexity that occur during secondary succession influence not only microbial taxonomic succession but also their functional traits (Kardol et al., 2006; Whalen et al., 2022). However, due to possible community characteristics like functional redundancy and dormancy, for example, the strength of association between microbial community composition and function (e.g., respiration, enzyme activity) related to soil organic matter (SOM) dynamics over forest secondary succession is unclear (G. Liu et al., 2023; Rask et al., 2010).

Functional succession in forests can also be characterized through microbial traits that govern how carbon is processed and retained in soil. Recently, microbial trait-based life history frameworks have been established to consider trade-offs that may be consequential during secondary succession (Bittleston et al., 2021; Cagle et al., 2026). Among these, the yield-acquisition-stress (Y-A-S) framework defines microbial life history strategies by how communities allocate assimilated carbon among growth yield, resource acquisition, and stress tolerance (Malik et al., 2020). Because these pathways compete for a finite carbon supply, the resulting trade-offs can be measured through microbial function. Early studies of forest functional succession focused on changes in microbial biomass, respiration, and nitrogen cycling in relation to plant biomass, hypothesizing that communities become more efficient over succession (Insam and Haselwandter, 1989; Zak et al., 1990). More recent studies have used molecular tools to track C-cycling functional genes (Zhong et al., 2018; Ranheim Sveen et al., 2025). However, few have linked functional and taxonomic succession, and their conclusions differ. For example, bacterial β-diversity and functional gene composition varied together along an old-field-to-forest chronosequence (Cline and Zak, 2015), whereas taxonomic diversity declined as functional potential expanded along a long-term restoration chronosequence (Goodall et al., 2026), consistent with functional redundancy. The Y-A-S framework may reconcile these findings by characterizing communities by their carbon allocation strategy rather than taxonomic identity alone. Carbon use efficiency (CUE), the proportion of assimilated carbon allocated to growth versus respired as CO_2_, captures the yield axis. CUE is a strong predictor of soil C storage globally (Manzoni et al., 2012; Tao et al., 2023), and is typically higher under nutrient-rich conditions and lower as resources become scarcer (Sinsabaugh et al., 2013). Extracellular enzyme activities are proxies for organic matter decomposition (Burns et al., 2013), capturing the acquisition axis, and reflecting the substrates that microbes are targeting (Baldrian et al., 2013). Accordingly, communities that invest more in resource acquisition tend to have lower growth yield (Malik et al., 2019). Substrate-induced respiration (SIR), the respiratory response to a pulse of labile carbon, complements these measures by indicating the size of the active, readily responsive microbial biomass, aside from taxonomy (Martens, 1995). Under the Y-A-S framework, the successional shift from labile, low C:N to lignin-rich inputs predicts a transition from yield-oriented to acquisition-oriented communities. Measured together, CUE, enzyme activity, and SIR provide a multifunctional signature of carbon allocation that can be paired with taxonomic data to test whether shifts in compositional and functional succession are coupled.

Studies of secondary succession have largely focused on changes in microbial community composition (Fierer et al., 2010; Kuramae et al., 2010; Zhou et al., 2017), leaving functional succession and its relationship to taxonomic change poorly understood (Schimel and Schaeffer, 2012; Graham et al., 2016). The strength of this relationship is likely dependent on the environmental context and the type of function being measured. For example, variations in substrate input and availability on the microscale may have a disproportionate effect on the microbial function of bulk soil (Pold et al., 2020). Specifically, substrate limitation can place direct constraints on microbial physiology and the functional potential of a community (Schimel, 2023), potentially leading to a decoupling of microbial community composition and microbial function. Thus, in such cases, environmental settings or substrate composition may explain microbial function better than taxonomy. This expectation is representative of the resource-ratio hypothesis, which proposes that succession is driven by changes in relative supply of limiting resources (Tilman, 1985). When applied to microbial communities, shifts in substrate ratios over succession, such as C:N, could alter microbial function directly through physiological responses, before or independent of changes in community composition (Tilman, 1985; Delgado-Baquerizo et al., 2017). Further, the strength of the relationship between microbial taxonomy and function may also depend on the type of microbial function and how closely it is related to microbial community composition. For example, evolutionarily broad functions, like denitrification and cellulose degradation, are widely distributed and representative of overall microbial composition, while functions such as nitrification of methanogenesis and lignin degradation are constrained to few taxa (Schimel and Schaeffer, 2012; Rocca et al., 2015). Thus, how closely related microbial taxonomy and microbial function are across succession will likely depend on whether the microbial function is a consequence of local environmental changes over succession or whether the specific trait is evolutionarily conserved such that functional changes may reflect the gain or loss of representatives capable of performing it (Martiny et al., 2013)

In this study we used an 87-year temperate forest pseudo-chronosequence, combining measures of POM C:N, microbial community composition, and functional assays of CUE, SIR, and extracellular enzyme activity to explore microbial functional succession and the strength of the relationship between bacterial and fungal composition to soil functions associated with C biogeochemistry over secondary successional time. We hypothesize that through succession, stand maturation and increasing litter chemical complexity will increase plant-derived soil C and C:N (H1). Further, we hypothesize that microbial taxonomic succession will proceed from fast-growing, rapid decomposers characteristic of early successional stands to slower-growing taxa characteristic of later successional forests, paralleling the successional trajectory of plant carbon inputs (H2). Finally, we hypothesize that microbial functions associated with carbon turnover will have a close relationship with bacteria in early succession, and in later succession, as more complex substrates dominate, fungi will exhibit a greater association with microbial functional succession (H3).

## Methods

### 2.1 Study location

To investigate the associations between taxonomic and functional secondary succession in forest soil, we leveraged the University of Michigan Biological Station (UMBS) ‘Burn Plots’, which comprise a long-term forest disturbance experiment located in the northern lower peninsula of Michigan (45°13.5’N 84°43’W). These plots were established to mimic logging and slash-fueled wildfires which were common in the upper Great Lakes Region in the early 20th century (Gates, 1930). All plots are located in a single ecosystem type, a high-level outwash plain. The soils are well-drained, sandy, mixed frigid Entic Haplorthods (Rubicon Series) (Gough et al., 2007). Pre-disturbance overstory vegetation was dominated by white pine (*Pinus strobus*), red pine (*Pinus resinosa*), and eastern hemlock (*Tsuga canadensis*). The logging and fire disturbance has promoted the current bigtooth aspen (*Populus grandidentata*)-dominated overstory composition while the understory is dominated by bracken fern (*Pteridium aquilinum*) (Gough et al. 2007). Previous work on this site has established that tree species diversity is positively correlated with stand age (p<0.01, R^2^ = 0.77; Wales *et al*. 2020). Mean annual temperature is 6.4°C and mean annual precipitation is 543.56 mm. The growing season is ~120 days (Gough et al., 2007).

The Burn Plots consist of six contiguous ~1 ha stands that create a chronosequence of stand age since disturbance; stands were clear-cut and burned in 1936, 1948, 1954, 1980, 1998, and 2017. A protocol was created for clear-cutting and burning for consistency across plots, in which residual biomass was evenly distributed across the site for the controlled fire. All stands share common vegetation species, soils, and climate, providing a unique opportunity to isolate and study functional succession dynamics over time without covariation in climatic or edaphic properties (Gough et al., 2007; Wales et al., 2020).

### 2.2 Soil sampling

Field sampling occurred in June of 2023 to capture SOM properties and microbial composition and function during a time that is representative of active growing season dynamics, when relatively larger inputs of labile C compounds are supplied to the soil by plants (Fahey and Hughes, 1994; Bohlen et al., 2001). Additionally, we avoided sampling during an especially dry period or directly after a precipitation event to avoid the pulse of microbial activity that can occur after rewetting (Birch 1958). ArcGIS Pro was used to establish 4 random sampling points within each stand. At each sampling point, a 10-meter transect was created and ten cores (5-cm diameter) were taken of the organic (O horizon) and mineral (A horizon) soil (0-15 cm depth). The cores were composited by horizon and plot (N=48 samples). Samples were stored on ice in the field until return to the lab. Upon return to the lab, homogenized soils were sieved to <2 mm and subsamples were either i) frozen at −80 °C for total DNA extraction, ii) air dried for soil chemical analysis, or iii) refrigerated at 4 °C for analyses of microbial activity.

### 2.3 Soil analysis

To determine the successional trajectory of plant-derived soil C, SOM was fractionated into POM and mineral-associated organic matter (MAOM). Briefly, 10 g of air-dried soil was combined with 30 mL of an aggregate dispersion solution (5% sodium hexametaphosphate) and shaken at 130 rpm for 18 hrs. Next, fractionation was performed using a Fritsch Automatic Wet Sieve Shaker (Fritsch, Idar-Oberstein, Germany). Soil <53 μm was operationally defined as MAOM, while soil >53 μm was defined as POM. The MAOM and POM fractions were dried at 75°C and ground in a ball-mill prior to CN combustion analysis.

### 2.4 Microbial functions

#### 2.4.1 Microbial CUE and SIR

Microbial CUE for the organic and mineral horizons was measured using a method similar to Kane et al. (2022) and microbial SIR was determined using the ^12+13^C respiration portion of microbial CUE. Soils were first preincubated for 7 days in the dark at 20 °C. After the preincubation, a 10-atom % ^13^C-glucose solution was added to bring a 50 g (dry weight equivalent; DWE) subsample of soil or 30 g (DWE) subsample of litter to 60% water-holding capacity (WHC); the microcosms were then incubated in air-tight mason jars (1 L) in the dark for 5 days at 20 °C. After 24 hrs (T1), 72 hrs (T3), and 120 hrs (T5), gas samples were taken and jars opened for ~10 min to reset ambient atmospheric conditions before being recapped and placed back in the dark to continue the incubation. Gas samples collected were analyzed for total C-CO_2_ (i.e., ^12^C-CO_2_ and ^13^C-CO_2_) using a Picarro G2201-i isotopic analyzer (Picarro Inc., Santa Clara, CA, USA).

Following the gas sampling at 120 hours, ^13^C-labeled microbial biomass was measured using a fast chloroform fumigation extraction following Vance et al. (1987). Briefly, ~5 g (DWE) subsamples were fumigated with chloroform under vacuum for 24 hrs, after which 25 mL aliquots of the extraction solution (0.5 M K_2_SO_4_) were added to each sample and shaken for 1 hr at 130 rpm. Samples were filtered (Whatman #40) and frozen at −20°C until analysis. Filtered samples were oven-dried at 60°C and ground prior to analysis on an Isotopic Ratio Mass Spectrometer (IRMS). CUE was calculated as ^13^C-biomass/ (^13^C-biomass + ^13^C-respired).

#### 2.4.2 C-acquiring enzyme activity

Assays to estimate the activity potential of microbially derived enzymes associated with C acquisition (i.e., β-1,4-Glucosidase (BG) and peroxidase (PER)) were performed utilizing methods by Saiya-Cork et al. (2002). Briefly, for mineral soil, 1 g of sample and 125 mL of 50 mM, pH 5.0, acetate buffer were combined and homogenized for 1 minute using a BioHomogenizer (BioSpec Products, Bartlesville, OK, USA). For the organic horizon, 0.5 g of sample and 150 mL of 50 mM, pH 5.0, acetate buffer were combined and homogenized for two 1-minute intervals. The slurry suspensions were continuously stirred on a magnetic stir plate to ensure homogeneity and plated within 30 minutes on 96-well microplates. BG activity potential was measured following a 4-hr incubation period at 20 °C using fluorometric assay with 365 nm excitation and 450 nm emission filters with 4-Methylumbelliferyl β-D-glucopyranoside as the substrate. PER activity potential was measured following an 18-hr incubation period at 20 °C using colorimetric assay by measuring absorbance at 450 nm with L-3,4 dihydroxyphenylalanine (L-DOPA) as the substrate and the addition of hydrogen peroxide to PER assays. A FLUOstar Omega microplate reader (BMG Labtech, Ortenberg, Germany) was used for all enzyme assays. Enzyme activity was expressed in units of nanomoles substrate oxidized per hour per gram.

### 2.5 Microbial Community Composition

Total DNA was extracted from 0.25 g of organic and mineral soils using the DNeasy PowerSoil Kit (Qiagen, Germany) following manufacturer’s instructions. Resulting DNA was stored at −80 °C. PCR reactions were performed using primer pairs that target the V4 region (~250 bp) of the 16S ribosomal RNA (16S) gene for bacterial communities (5’-3’; 515f GTGCCAGCMGCCGCGGTAA, 806r GGACTACHVGGGTWTCTAAT; Turner *et al*. 1999; Kozich *et al*. 2013), and the internal transcribed spacer region 2 (ITS2) (~350-500 bp) for fungal communities (fITS7 GTGARTCATCGAATCTTTG, ITS4 TCCTCCGCTTATTGATATGC) (White *et al*. 1990; Ihrmark *et al*. 2012). 16S and ITS2 amplicon DNA were shipped on dry ice to Michigan State University’s Genomics Core (East Lansing, MI, USA) for library preparation and paired-end sequencing on a MiSeq (2 x 300 bp, Illumina, San Diego, CA, USA). All sequences are publicly available in the NCBI SRA under BioProject XXXXXXX [will be made available upon acceptance]. All analyzed data are available through Dryad under accession YYYYYY [will be made available upon acceptance].

16S and ITS2 sequences were processed using the DADA2 pipeline in R (Version 4.5.2; R Core Team, 2025) to identify amplicon sequence variants (ASVs). Bacterial and fungal ASV taxonomic classification was performed using SILVAv138.1 and UNITEv9.0, respectively (McLaren and Callahan, 2021; Abarenkov et al., 2022). For 16S and ITS2 ASVs, analyses were performed using phyloseq (McMurdie and Holmes, 2013) and microViz (Barnett et al., 2021). Bacterial and fungal α-diversity was quantified as the Shannon Index (Shannon, 1948), as well as its specific components; richness (observed ASVs) and evenness (Pielou’s; Pielou 1966).

To transform taxonomic relative abundance values to absolute abundance, relative abundances of ASVs were multiplied by the total number of 16S or ITS2 sequences as determined by quantitative PCR (qPCR). All qPCR reactions were performed in triplicate and consisted of 1.5 μL of DNA template, 20 μM forward and reverse primers, 5 μL of SsoAdvanced Universal Sybr Green Supermix (BIO-RAD, Hercules, CA, USA) and molecular grade water to a final volume of 10 μL per reaction. Thermal cycling was done on a CFX96 Real-Time PCR Detection System (BIO-RAD, Hercules, CA, USA). Thermal cycling conditions for 16S were 95°C for 5 min, followed by 38 cycles of 95°C for 15 sec, 47°C for 10 seconds, and 72°C for 30 seconds. Thermal cycling conditions for ITS2 were 98°C for 3 min, followed by 36 cycles of 95°C for 15 sec, 55°C for 10 sec, and 72°C for 30 sec. Gene abundance was determined against a standard curve.

### 2.6 Statistical Analysis

All statistical analyses were conducted in R, and all data were visualized using ggplot2 (Wickham, 2016). Prior to analysis, normality was assessed using Shapiro-Wilk tests where relevant, and variables that did not meet assumptions of normality were log-transformed. When reporting results, 6 years since disturbance (YSD) and 25 YSD were considered relatively early succession, 43 YSD and 69 YSD were considered mid succession, and 75 YSD and 87 YSD were considered late succession. Two-way ANOVAs with Tukey multiple comparison test were used to evaluate the effects of YSD, soil horizon, and their interaction on soil properties, microbial diversity indices, and microbial functional estimates. For microbial properties that were not well fit to a linear model across the experiment, potential non-linear temporal trends were accounted for by modeling YSD using second-order (quadratic) orthogonal polynomial contrast (poly(YSD, 2)). For all analyses, p-values < 0.05 were considered significant and p-values between 0.05 and 0.10 were considered marginally significant (*α*= 0.1) for both linear and non-linear models. When reporting significance, both linear and non-linear models were considered. Following ANOVA, post-hoc comparisons were conducted using estimated marginal means (Lenth, 2025).

Microbial community composition was visualized using non-metric multidimensional scaling (NMDS) based on Bray-Curtis and differences in composition were analyzed by permutational multivariate analysis of variance (PERMANOVA) with 999 permutations, using the adonis function in vegan (Oksanen et al., 2026). Pairwise PERMANOVA was used to compare taxonomic differences between time points and individual groups. To assess microbial multifunctionality across soil horizons and successional time, a functional matrix was constructed from a matrix containing microbial functional parameters (CUE, SIR, BG) that exhibited significant differences across time using PERMANOVA as described above. Prior to analysis, microbial functional data were range-standardized using “range” within the decostand function and dissimilarity among samples was calculated as Euclidean distance. To determine whether microbial community composition explained microbial function, and whether the composition-function relationship changed with stand age, we used distance-based redundancy analysis (dbRDA; Legendre and Anderson 1999). Bacterial and fungal community composition were each summarized as the first two axes of a PCoA of Bray-Curtis dissimilarities calculated on absolute abundances. Separate dbRDA models were fitted for bacteria and fungi, each including standardized POM-C, the two PCoA axes, YSD and the PCoA x YSD interactions as explanatory terms. Soil horizon was included as a conditioning variable to remove its effect before the other terms were tested. Terms were tested sequentially with 999 permutations, and the model fit was summarized as adjusted R^2^.

Lastly, to identify relationships between microbial composition and function over successional time, we fitted a linear mixed-effects model for each combination of taxon and function using the lme4 package (Bates et al., 2015). Each model included the taxon’s log-transformed abundance, YSD, their interaction and horizon as fixed effects, and plot as a random intercept to account for repeated sampling across horizons. Microbial abundances and functional variables were *z*-standardized, so slopes represent the change in function (in standard deviations) per standard-deviation change in abundance. The significance of fixed effects was evaluated with type III *F*-tests using Satterthwaite’s approximation for the denominator degrees of freedom (lmerTest package; Kuznetsova *et al*. 2017). A significant abundance x YSD interaction was taken to indicate that the relationship between taxon abundance and function changed with successional age. Interaction *P*-values were adjusted for multiple testing across the seven taxa within each function using the Benjamini-Hochberg procedure (Benjamini and Hochberg, 1995). Slopes of each function on abundance at each YSD with 90% confidence intervals and tests against zero were estimated with the emmeans package. These slopes tested were used to describe the form of significant interaction and are reported without adjustment.

## Results

### 3.1 POM mass and complexity over successional time

Within the mineral soil, POM was used as a proxy to determine changes in plant inputs to soil over succession. POM-C increased by 168% overall across the chronosequence (Fig. 1A; p<0.001), though it exhibited an initial drop during early succession (6 to 25 YSD; 14.32 μg g^-1^ dry soil [ds] to 8.21 μg g^-1^ ds), followed by an increase during mid-late succession, with the greatest concentration observed during late succession (87 YSD; 22.05 μg g^-1^ ds; Tukey post-hoc, p < 0.05). Similarly, POM-N increased over successional time (p<0.001). This was driven by a ~3.5-fold increase in POM-N between early and late succession (25 to 87 YSD; ~0.42 μg g^-1^ ds to ~1.68 μg g^-1^ ds; Tukey post-hoc, p<0.01). POM-C:N slightly differed over successional time (p<0.05), solely driven by a 53% increase in POM C:N during mid-succession (43 YSD to 69 YSD; Fig. 1B).

**Figure 1.**
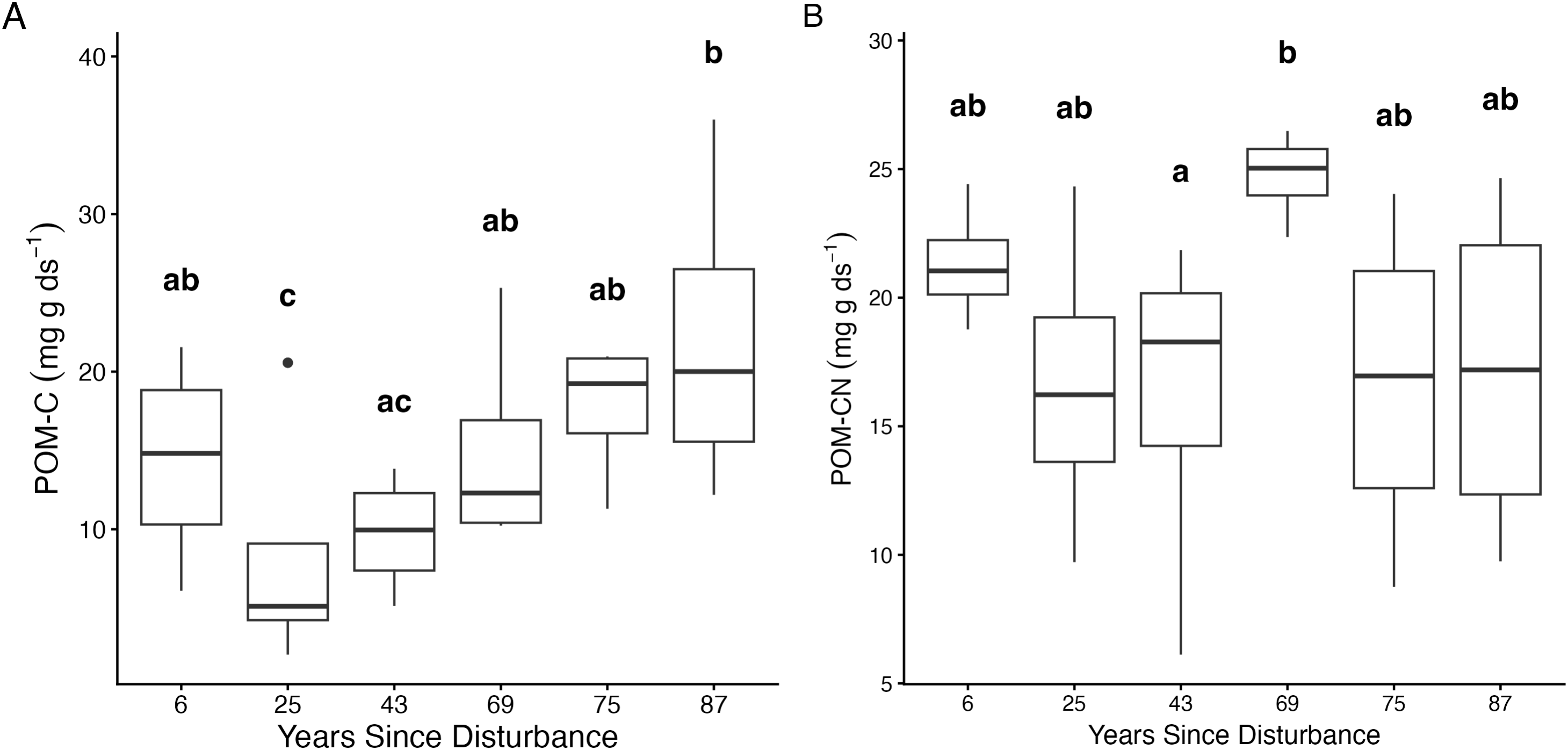
Response of (A) POM-C, and (B) POM-C:N across successional time. Data is summarized as the median, interquartile range and 1.5 x interquartile range Different letters indicate statistical significance between years since disturbance (one-way ANOVA with Tukey’s HSD, p<0.05).

### 3.2 Soil microbial α-diversity and community composition across succession

Bacterial Shannon diversity and richness did not vary by successional time, though they did differ by horizon (horizon effect, p = 0.036); diversity was lower in the mineral horizon (4.85±0.23) compared to the organic horizon (4.97±0.17). This difference was driven by evenness (Pielou index; p<0.001), as bacterial richness (observed ASVs) neither differed by horizon nor over successional time (Supplemental Table 1; Figure 2). For fungi, diversity and richness varied over successional time, though this also differed by horizon (*Time × Horizon*, p < 0.05). These differences in diversity over successional time were driven by changes in the mineral and not the organic horizon (Tukey HSD, p <0.1). Though significant pairwise changes to fungal Shannon through time were isolated to a single comparison, as fungal diversity index dropped 19.5% from early to mid-succession (6 YSD to 43 YSD) and was similar across other time points (Supplemental Table 2). Fungal richness also exhibited only a single significant pairwise comparison where it decreased by 35% from early to mid-successional years (p<0.05). Fungal evenness increased by ~17.7% over successional time, and this response was similar across both organic and mineral horizons (time effect, p = 0.031).

**Figure 2.**
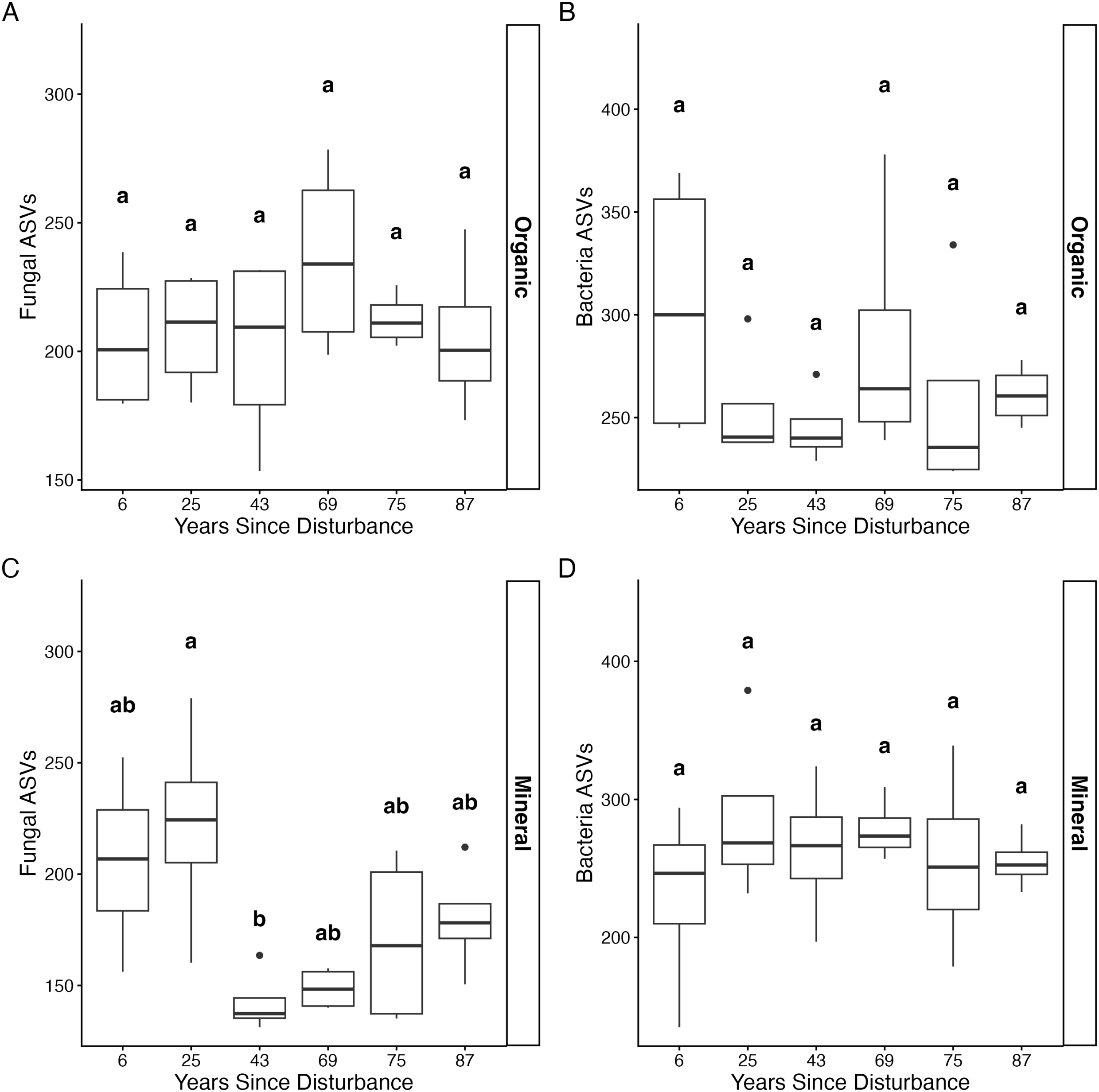
Fungal and bacterial richness indicated by observed ASVs. Data is summarized by the median, interquartile range and 1.5 x interquartile range. Different letters indicate statistical significance between years since disturbance (one-way ANOVA with Tukey’s HSD, p<0.05).

Bacterial community composition varied over successional time, though this effect differed by horizon (*Time × Horizon, p* < 0.05). Specifically, in the organic horizon, bacterial community composition in early succession (6 YSD) was significantly different from all other successional years (pairwise PERMANOVA, p<0.1; Figure 3A; Supplemental Table 3). Additionally, at 25 YSD, community composition differed from late successional stands (75 and 87 YSD; pairwise PERMANOVA, p<0.1). In the mineral horizon, bacterial composition did not vary across successional years (pairwise PERMANOVA, p>0.1; Figure 3C). Fungal community composition varied across successional time, though this effect differed by horizon (*Time × Horizon, p* <0.001). In the organic horizon, early successional (6 YSD) fungal community composition was distinctly different from all other years (pairwise PERMANOVA, adjusted p<0.1; Figure 3B; Supplemental Table 4). Additionally, 25 YSD community composition was different from all other years except 43 YSD. This trend was also seen in the mineral horizon, with 6 YSD being different from other stages of succession (pairwise PERMANOVA, adjusted p<0.1; Figure 3D).

**Figure 3.**
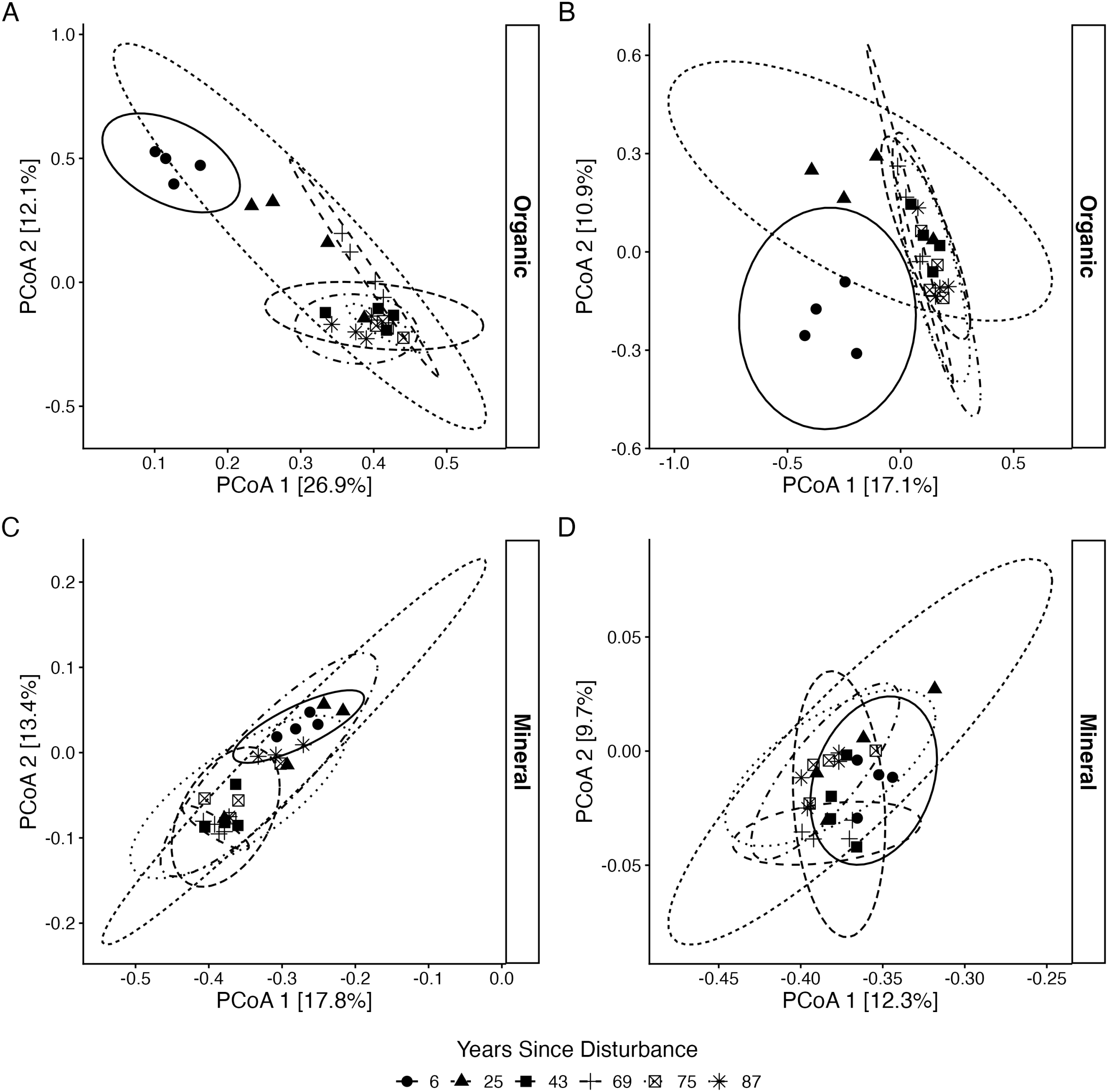
Principle coordinal analysis (PCoA) analysis of microbial community dissimilarity in the organic horizon of (A) bacteria and (B) fungi, and mineral horizon (C) bacteria, and (D) fungi. Points and ellipses represent years since disturbance. Ellipses represent 95% Cis for each year. Comparative statistics can be found in Tables S3 and S4.

To examine the changes in the absolute abundance (hereafter, “abundance”) of bacterial taxa across this successional experiment, we focused on taxa within the most abundant 100 classes and that have been also previously implicated in carbon and nutrient cycling. Namely, we focused on Acidobacteriae, Actinobacteria, Alphaproteobacteria, Bacilli, Bacteroidia, and Verrucomicrobiae (Supplemental Figure 1A; Fierer *et al*. 2007; Lladó *et al*. 2017; Wu *et al*. 2024; Naziębło *et al*. 2026). The abundance of these taxa responded differently to successional stage and soil horizon. The abundance of Acidobacteriae, Actinobacteria, Alphaproteobacteria and Verrucomicrobiae differed over time, and this effect differed linearly by horizon (*Time ×Horizon*: p<0.05), while Bacilli and Bacteroidia did not differ over time or by horizon.

Including a non-linear (i.e., parabolic) term for YSD did not improve model fit. Differences of Acidobacteriae, Actinobacteria, Alphaproteobacteria and Verrucomicrobiae across time and by horizon was driven by the organic horizon, not the mineral horizon. Within the organic horizon, Acidobacteriae and Actinobacteria abundance decreased over successional time (p<0.01), whereas Alphaproteobacteria abundance increased by 38.4% during early succession (6 to 25 YSD; p<0.001), stabilizing after 25 YSD. Verrucomicrobiae abundance initially declined from early to mid-successional years (6 to 25 and 43 YSD; p<0.05) and its abundance was unchanged after 69 YSD.

For fungi, the top 100 fungal classes were also further reduced to include classes implicated in carbon and nutrient cycling, yielding Sordariomycetes, Agaricomycetes, Leotiomycetes, Dothideomycetes and Eurotiomycetes as focal classes (Schneider et al., 2012; Štursová et al., 2012; Martino et al., 2018; Koechli et al., 2019; Wang et al., 2020). The abundance of these specific fungal taxa had varied responses across successional time. Specifically, Sordariomycetes, Agaricomycetes, and Leotiomycetes abundance differed significantly(linearly) over time, and this effect differed by horizon (*Time × Horizon, p*<0.05), while Dothideomycetes and Eurotiomycetes abundances did not differ over time or by horizon. Including a non-linear (i.e., parabolic) term for YSD did not improve model fit. In the organic horizon, Sordariomycetes abundance peaked during mid-succession (6 and 25 to 69 YSD; p<0.01), while there were no changes in the mineral horizon. In contrast, Agaricomycetes abundance increased in the mineral horizon by 14.9% over succession (Supplemental figure 1B; 6 to 87 YSD; p<0.001), although there was no change in the organic horizon. In the mineral horizon, Leotiomycetes abundance decreased 67.4% from early to mid-succession (6 to 43 YSD; p<0.001) before recovering in later-successional years (Fig. 4B; p<0.05), though there was no change in the organic horizon.

**Figure 4.**
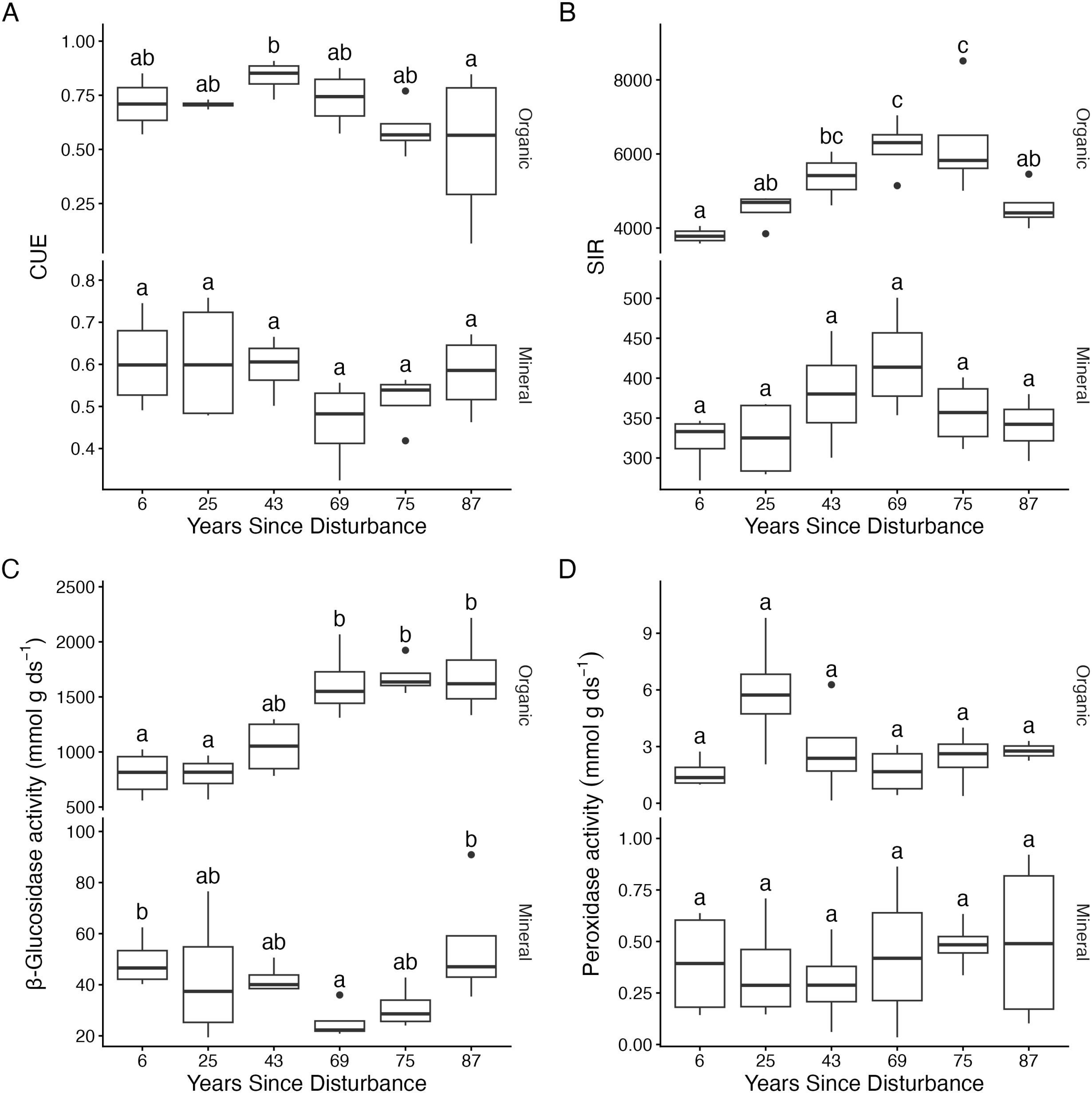
CUE (A), SIR (B), BG activity (C), and PER activity (D) across successional time split by soil horizon. Different letters indicate statistical significance between years since disturbance (one-way ANOVA with estimated marginal means, p<0.05).

### 3.3 Microbial functional succession

Select microbial functions that mediate soil C cycling were estimated, namely, CUE, SIR, and enzyme activity (i.e., BG and PER). CUE varied across succession linearly (p<0.05), although including a non-linear (i.e., parabolic) term for YSD significantly improved model fit (F_2,42_ = 3.27, p = 0.048, Δ*AIC* ≈ 2.96). Thus, CUE significantly varied across the experiment non-linearly, though this effect also differed by horizon (poly (*Time*, 2) × *Horizon*, p<0.05; Figure 4A). In the organic horizon, CUE exhibited a 22% increase from early to mid-successional years followed by a decline during late succession. CUE did not change across the experiment in the mineral horizon. SIR varied across succession linearly (p<0.05), though using a non-linear (i.e., parabolic) term for YSD significantly improved model fit (F_2,42_ = 14.01, p < 0.001, Δ*AIC* ≈ 20.5). SIR varied non-linearly across successional time though it also differed by horizon (poly (*Time, 2) × Horizon*, p<0.001; Figure 4B). In the organic horizon, SIR specifically increased by 71.3% from early to mid-succession, followed by a 17.8% decrease in late succession. In the mineral horizon, SIR did not change across the experiment. BG activity varied across time linearly (p<0.05), although including a non-linear (i.e., parabolic) term for YSD significantly improved model fit (F_2,42_ = 4.84, p = 0.013, Δ*AIC* ≈ 6.0). BG varied across the experiment in a non-linear manner, though the response differed by horizon (poly (*Time, 2) × Horizon*, p<0.001; Figure 4C). In the organic horizon, BG activity potential more than doubled over successional time (p<0.05), whereas, in the mineral horizon, BG decreased from early to mid-succession followed by a recovery to similar values to early succession during late succession (p<0.05). PER activity did not change across successional time, although it was higher in the organic horizon than the mineral horizon (p<0.001).

### 3.4 Drivers of microbial function and taxon-specific relationships with microbial function across succession

Horizon explained 72% of the variation in microbial functions (CUE, SIR, BG) when considered together. After accounting for horizon, POM-C explained 6% of microbial functional variation (dbRDA, p<0.001). Neither bacterial (Acidobacteriae, Actinobacteria, Alphaproteobacteria, and Verrucomicrobiae) nor fungal (Sordariomycetes, Agaricomycetes, and Leotiomycetes) community composition explained microbial function independently (bacterial and fungal p > 0.10). However, the relationship between community composition and function changed over succession for both bacteria (*PCoA1 × Time*, p<0.001) and fungi (*PCoA1×Time*, p<0.001). Together, bacteria and fungi accounted for ~6% of microbial functional variation.

To examine the relationship of individual microbial functions across succession of select bacterial taxa, specific bacterial taxa were selected if their abundance changed over succession. Namely, Alphaproteobacteria, Acidobacteriae, Actinobacteria, and Verrucomicrobiae abundances changed over succession (Section 3.2) and were included in this analysis. For CUE, although the relationship between bacterial taxon abundances and CUE did not change across succession (Linear mixed-effects model, p>0.10), there were time points in which a few bacterial taxa exhibited a relationship with CUE. Specifically, during mid succession, Alphaproteobacteria and Actinobacteria abundances had positive relationships with CUE, while Acidobacteriae abundance had a negative relationship (69 YSD; p<0.10; Figure 5A). The relationship between SIR and Alphaproteobacteria, Acidobacteriae and Verrucomicrobiae changed over succession (Linear mixed-effects model, p<0.10) and the strength of that relationship varied by successional time (p<0.10; Figure 5B). Additionally, Actinobacteria was related to SIR at specific points during succession (p<0.10). In early succession, Alphaproteobacteria abundance had a negative relationship with SIR (6 YSD; p<0.10), while Acidobacteriae and Verrucomicrobiae abundances were positively related to SIR (6 YSD; p<0.05). Additionally, Actinobacteria abundance had a positive relationship with SIR during mid succession (69 YSD; p<0.10). The relationship between BG and Alphaproteobacteria, Acidobacteriae and Verrucomicrobiae abundances varied over succession (Linear mixed-effects model, p<0.10) and, alongside Actinobacteria, had significant relationships with BG at specific instances across succession. In early succession (6 and 25 YSD), Alphaproteobacteria abundance had a negative relationship with BG (p<0.05), while Acidobacteriae and Verrucomicrobiae abundances had positive relationships with BG (p<0.10). Additionally, during late succession, Actinobacteria abundance was positively related to BG (87 YSD; p<0.10).

**Figure 5.**
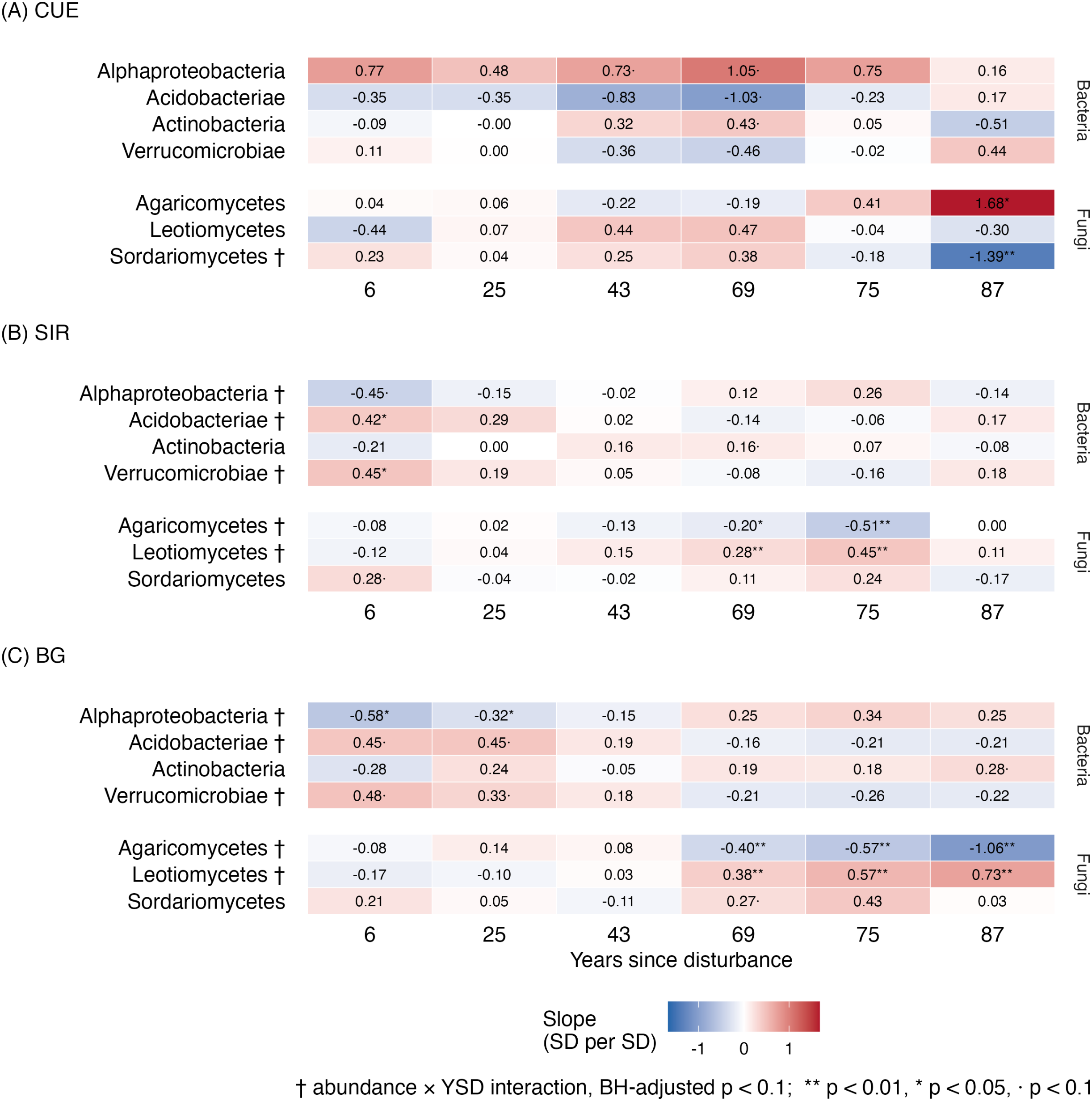
Relationships between the absolute abundances of bacterial and fungal taxa and microbial function across year since disturbance (YSD). Each cell shows the standardized slope of (A) CUE, (B) SIR or (C) BG on the log-transformed absolute abundance of each taxon, at each YSD. Slopes are standard deviations of the function per standard deviation of abundance as estimated from linear mixed models with abundance x YSD and horizon as fixed effects and plot as a random intercept. Blue cells indicate negative relationships and red cells positive ones. Color intensity reflects slope magnitude. †taxa whose relationship with the function changed significantly with YSD (abundance x YSD, Bejamini-Hochberg-adjusted p<0.1 across the seven taxa within each function.

For fungi, select taxa were also chosen if their abundance changed over succession. Specifically, Agaricomycetes, Leotiomycetes and Sordariomycetes abundances changed over succession (Section 3.2). The relationship between microbial taxon abundance and CUE changed across succession for one taxon, Sordariomycetes abundance (*Abundance × Time*, adjusted p = 0.016; Figure 5A); although, alongside Sordariomycetes abundance, Agaricomycetes abundance had time-specific relationships with CUE during succession. During late succession, Agaricomycetes abundance had a strong positive relationship with CUE (87 YSD; p<0.01) and Sordariomycetes abundance was strongly negatively associated with CUE (87 YSD; p<0.001). For SIR, Agaricomycetes abundance decreased while Leotiomycetes increased over succession (*Abundance × Time*, adjusted p<0.05; Figure 5B). During early succession, Sordariomycetes abundance had a positive relationship with SIR (6 YSD; p<0.10), whereas in mid- to late-succession (69 to 75 YSD), SIR was positively related to Leotiomycetes abundance (p<0.05) and negatively related to Agaricomycetes abundance (p<0.05). For BG, Agaricomycetes and Leotiomycetes changed over succession (*Abundance × Time*, p<0.05; Figure 5C). During mid- to late-succession (69 YSD to 87 YSD) BG was positively associated with Leotiomycetes abundance (p<0.01) and negatively associated with Agaricomycetes abundance (p<0.001). Sordariomycetes had a positive relationship with BG during mid succession (69 YSD; p<0.10).

## 4. Discussion

In this study we observed that microbial functions associated with soil C cycling during secondary succession are related to microbial taxonomy, although their specific relationships vary with time. Specifically, we found that bacterial and fungal communities, CUE, SIR and BG activity all shifted over succession, though these shifts were observed predominantly in the organic horizon. These findings are interpreted within a life-history framework, in which the microbial functional contribution of microbial taxa reflects the strategy it expresses under resource conditions rather than its identity alone (Ho et al., 2017; Malik et al., 2020).

### 4.1 Plant input quantity and quality across succession

POM-C increased by 168% during succession, indicating that plant input quantity changed during succession, supporting H1. POM-C:N increased 53% between 43 and 69 YSD (Figure 1) but did not change significantly from early to late succession, only partially supporting H1. POM-C accumulation throughout succession is consistent with the transition from early successional litter, like bracken fern (*Pteridium* aquilinum), red maple (*Acer rubrum)* and white pine (*Pinus strobus)* saplings, toward more structural C-rich litter from overstory development species such as white pine and bigtooth aspen (*Populus grandidentata*) (Gough et al., 2007; Nave et al., 2025). This transition also explains the increase in POM-C:N in mid-succession, although, because the POM-C:N did not change significantly over succession, plant input quantity may explain microbial strategies rather than N limitation (Sinsabaugh et al., 2013).

### 4.2 Taxon-function linkages depend on successional stage

The central finding of this study is that there were not consistent relationships between the abundance of microbial taxa and C-cycling functions. Instead, their emergence depended on successional stage and microbial domain (Figure 5). For example, for SIR and BG, the abundances of three bacterial and two fungal classes had significant relationships with microbial function, and this relationship differed across succession. In early succession, bacterial taxa were most strongly related to microbial function and whereas fungal taxa became the dominant relationship in later succession. This pattern is consistent with the transition in dominance from bacteria to fungi during secondary succession (Zhou et al., 2017), and with fungal control of relatively later-successional C-cycling (Clemmensen et al., 2015; Cline and Zak, 2015). However, previous studies have inferred microbial functional consequences due to changes in community composition rather than estimated the associated functions directly as was done here. Thus, by directly relating microbial taxon abundance to microbial functions, our results indicate that microbial groups most strongly related to microbial function shift across succession.

#### 4.2.1 Microbial function shifts over succession

In the organic horizon, CUE increased by 22% and SIR by 71.3% from early to mid-succession and then declined in later successional stages, whereas BG activity doubled across the chronosequence (Figure 4). Our third hypothesis (H3) posited that microbial functions and their relationship to microbial community composition would be related to substrate inputs (estimated by POM-C), which was supported for enzyme investment but only partially for CUE and SIR. The parabolic patterns observed in CUE and SIR, combined with a linear increase in enzyme investment, is consistent with the yield-acquisition-stress tolerance (Y-A-S) framework (Malik et al., 2020). For example, relatively lower CUE and SIR in early succession suggest a community allocating C to acquisition for maintenance (A traits) rather than growth (Y traits) (Manzoni et al., 2012). Decreases in CUE and SIR in late succession, despite continued POM-C accumulation, coincided with the highest BG activity. Because POM-C:N did not change across succession, decreases in CUE and SIR are unlikely to reflect increasing stoichiometric imbalance between substrates and microbial N demand as may be expected (Manzoni et al., 2012). Instead, the accumulation of plant inputs (Figure 1A) may have required extracellular enzyme investment to support acquisition for microbial metabolism, which is energetically costly and reduces the C available for biomass production (Allison, 2012; Malik et al., 2020). This is consistent with a shift toward resource-acquisition strategy (A traits) of the Y-A-S framework. BG, which hydrolyzes cellulose-derived oligosaccharides, increased over succession while PER did not (Figure 4C & 4D), suggesting communities invested more in polysaccharide degradation rather than oxidative decomposition. The lack of change in PER activity over time, consistent with the lack of change in POM-C:N from early to late succession, suggests that free-living microbes in older stands do not need to increase investment in oxidative enzymes to access lignin-protected N to support their metabolism.

#### 4.2.2 Microbial taxa shift over succession

It was expected that fast-growing, copiotrophic taxa would dominate in early succession, followed by slower-growing, oligotrophic taxa in later succession (H2). However, we found that putatively copiotrophic Alphaproteobacteria had a 16.2 % increase over succession (6 to 87 YSD), while there was a 38.3% decrease in abundance of putatively oligotrophic Acidobacteriae and Verrucomicrobiae over succession (6 to 87 YSD; Supplemental Figure 1), rejecting H2. Our findings are consistent with others that observed oligotrophic bacteria dominating early stages of secondary succession (Shao et al., 2019), although, a recent global meta-analysis found the opposite trend (Muhammad et al., 2026). This discrepancy could be because of the imprecision of assigning lifestyle to taxa at lower resolution (i.e., phylum, class) as within a given phylum or class, taxa can show mixed life history traits (Morrissey et al., 2016a; Papp et al., 2020), suggesting that overall classification may not be representative of all constituents (Stone et al., 2023).

Fungal communities were more responsive than bacterial communities to the previously described changes in the plant communities in these sites across succession (Gough et al., 2007; Wales et al., 2020), aligning with previous literature (Montagna et al., 2018; Wang et al., 2025). In the organic horizon, members of the Sordariomycetes, a class of relatively fast-growing saprotrophs, putatively copiotrophic, peaked in mid-succession, coinciding with the observed rise of POM here. This parallel increase suggests a response of Sordariomycetes to fresh litter inputs, as has been previously observed (Veen et al., 2021). Because fungi are often closely associated with their host plants, the establishment of an overstory across succession can cause shifts in fungal community composition (Prescott and Grayston, 2013; Martínez-García et al., 2015), like increasing ectomycorrhizal (ECM) fungi. As Sordariomycetes fell in abundance across succession, an increase in mineral-horizon Agaricomycetes (a class that includes ECM taxa) during early succession (6 to 25 YSD), whose abundance steadied over relatively later periods of succession, likely reflects colonization by ECM fungi, which are slower-growing or oligotrophic. The colonization of more oligotrophic taxa as host trees re-establish supports H2.

#### 4.2.3 Specific relationships between taxonomic and functional succession varied across time

It was expected that microbial functions would exhibit a closer relationship with bacteria in early succession, and fungi would exhibit greater association with microbial functions in later succession (H3). Indeed, in this study, during early succession (6 to 25 YSD), bacterial taxa exhibited strong relationships with microbial functions which became less significant over succession. Specifically, SIR and BG were positively associated with the abundances of Acidobacteriae and Verrucomicrobiae, whereas BG was negatively associated with the abundances of Alphaproteobacteria (Figure 5B & 5C). Thus, oligotrophic bacteria may be primary contributors to soil C processing when labile substrates are less available soon after a disturbance event (Fierer et al., 2007; Ho et al., 2017), like Acidobacteriae and Verrucomicrobiae. Further, the negative association between Alphaproteobacteria and BG suggests that these putative copiotrophs may act as “cheaters”, exploiting the products of enzyme activity of other microbes (Allison, 2005). This aligns with previous research showing that BG enzymes are often exploited as a public good by opportunists (Berlemont and Martiny, 2013; Ramin and Allison, 2019), such as Alphaproteobacteria. As succession progressed, these bacterial relationships to microbial functions weakened, implying that the functional importance of bacteria decreases as succession continues.

In later succession (69 to 87 YSD), relationships between microbial composition and function shifted from bacterial to fungal importance. For example, in these years, SIR and BG were negatively associated with the abundance of Agaricomycetes and positively associated with the abundance of Leotiomycetes, with both relationships strengthening with succession (Figure 5B & 5C). As some members of the Agaricomycetes are ECM fungi (Sato, 2024), which are considered oligotrophs, the negative relationship of Agaricomycetes with SIR and BG aligns with the “Gadgil effect”, in which ECM fungi suppress free-living saprotrophs through competition for N and water (Gadgil and Gadgil, 1971; Bending, 2003), the strength of which is heavily context dependent (Fernandez and Kennedy, 2016). ECM fungi receive C directly from host roots, having little need for enzymes such as BG (Lindahl and Tunlid, 2015). Similarly, along a managed *Pinus sylvestris* chronosequence, ECM became dominant toward late succession, repressing saprotrophic fungi that produce enzymes like BG (Kyaschenko et al., 2017). In contrast, Leotiomycetes include ericoid mycorrhizal fungi, which dominate root-associated communities in late-successional boreal forests (Clemmensen et al., 2015) and whose genomes retain a saprotroph-like assortment of polysaccharide-degrading enzymes (Martino et al., 2018). Their positive association with BG suggests that Leotiomycetes sustain hydrolytic C processing in mature stands.

### 4.3 Microbial community composition weakly predicts microbial function

Horizon explained 72% of the variation in microbial function. Of the remaining 28% of unexplained variation, POM-C accounted for 21% (6% of total variation including horizon), and bacterial and fungal composition together, another 21% (6% of total). The dominance of horizon likely reflects substrate availability differences as well as moisture and mineral protection differences between organic and mineral horizons, which may limit microbial activity. Neither bacterial nor fungal composition was a significant predictor on its own, yet both interacted with successional time. This suggests that microbial compositional and functional relationships varied in strength or direction across succession, so likely their effect was reduced when considered wholly across succession, which is consistent with the stage-dependent composition-function associations (Figure 5). Two further factors may explain weakness in these relationships. Functional redundancy within and among classes allows communities of various composition to perform similar process rates (Allison and Martiny, 2008; Louca et al., 2018), and class-level analysis can conceal trait variation because traits such as substrate use, growth rate and enzyme production are conserved only at finer phylogenetic resolution (Martiny et al., 2015; Morrissey et al., 2016b). Therefore, taxonomy can carry functional information only when interpreted when successional and resource contexts are considered (Glassman *et al*. 2018), and assuming constant composition-function relationships likely underestimates the functional importance of community composition. Thus, predictive frameworks linking microbial communities to soil C cycling should incorporate how resource conditions shape the expression of microbial strategies, rather than relying on taxon abundance alone (Wieder et al., 2013; Malik et al., 2020).

### 4.4 Limitations

Our study used a pseudo-chronosequence, in which stands at various stages of secondary succession were sampled at a single time point and used represent successional stages. This space-for-time substitution assumes that all stands began from similar conditions and are following the same successional trajectory (Walker et al., 2010). Ideally, trends seen here would be verified by repeated sampling of the same stand over time. Future study would benefit from assessments of active microbial communities (e.g., RNA sequencing) rather than assessing them from their DNA signature as we do here, which may help more deeply evaluate the relationship between bacterial and fungal composition and function. In addition, life-history traits inferred from 16S rRNA and ITS2 taxonomic profiles are inferences rather than direct measurements, as ribosomal gene sequencing does not measure traits directly, and trait-based frameworks rely on traits being sufficiently conserved among related taxa. Future work should consider the use of stable isotope probing to better determine how life history traits vary and relate to function across succession.

## 5. Conclusions

Over this 87-year successional pseudo-chronosequence, the accumulation of plant-derived C was followed by a restructuring of soil bacterial and fungal communities and shifts in microbial function from growth yield toward resource acquisition. Microbial community composition alone explained little of microbial function. Instead, microbial taxon-function relationships changed with stand age. In early succession, oligotrophic bacteria were coupled to C cycling processes. In late succession, fungi became the dominant relationships to function in late succession, although their specific taxa had opposing relationships with function. Together, these findings suggest that the functional consequences of changes in microbial community is dependent on the resource context, and that the same taxa may contribute differently to soil C cycling as plant-input changes. Linking microbial life-history strategies with measures of resource supply, rather than relying solely on taxonomic composition, may improve predictions of soil C cycling during ecosystem recovery from disturbance.

## Notes

### Competing Interest Statement

The authors have declared no competing interest.

## References

Abarenkov, K., Zirk, A., Piirmann, T., Pöhönen, R., Ivanov, F., Nilsson, R.H., Kõljalg, U., 2022. UNITE general FASTA release for Fungi. doi:10.15156/BIO/2483911

Allison, S.D., 2012. A trait-based approach for modelling microbial litter decomposition. Ecology Letters 15, 1058–1070. doi:10.1111/j.1461-0248.2012.01807.x

Allison, S.D., 2005. Cheaters, diffusion and nutrients constrain decomposition by microbial enzymes in spatially structured environments. Ecology Letters 8, 626–635. doi:10.1111/j.1461-0248.2005.00756.x

Allison, S.D., Martiny, J.B.H., 2008. Resistance, resilience, and redundancy in microbial communities. Proceedings of the National Academy of Sciences 105, 11512–11519. doi:10.1073/pnas.0801925105

Baldrian, P., Kolařík, M., Štursová, M., Kopecký, J., Valášková, V., Větrovský, T., Žifčáková, L., Šnajdr, J., Rídl, J., Vlček, Č., Voříšková, J., 2012. Active and total microbial communities in forest soil are largely different and highly stratified during decomposition. The ISME Journal 6, 248–258. doi:10.1038/ismej.2011.95

Baldrian, P., Šnajdr, J., Merhautová, V., Dobiášová, P., Cajthaml, T., Valášková, V., 2013. Responses of the extracellular enzyme activities in hardwood forest to soil temperature and seasonality and the potential effects of climate change. Soil Biology and Biochemistry 56, 60–68. doi:10.1016/j.soilbio.2012.01.020

Barnett, D.J.M., Arts, I.C.W., Penders, J., 2021. microViz: an R package for microbiome data visualization and statistics. Journal of Open Source Software 6, 3201. doi:10.21105/joss.03201

Bates, D., Mächler, M., Bolker, B., Walker, S., 2015. Fitting Linear Mixed-Effects Models Using lme4. Journal of Statistical Software 67, 1–48. doi:10.18637/jss.v067.i01

Bending, G.D., 2003. Litter decomposition, ectomycorrhizal roots and the ‘Gadgil’ effect. New Phytologist 158, 228–229. doi:10.1046/j.1469-8137.2003.00752.x

Benjamini, Y., Hochberg, Y., 1995. Controlling the False Discovery Rate: A Practical and Powerful Approach to Multiple Testing. Journal of the Royal Statistical Society: Series B (Methodological) 57, 289–300. doi:10.1111/j.2517-6161.1995.tb02031.x

Berlemont, R., Martiny, A.C., 2013. Phylogenetic Distribution of Potential Cellulases in Bacteria. Applied and Environmental Microbiology 79, 1545–1554. doi:10.1128/AEM.03305-12

Birch, H.F., 1958. The effect of soil drying on humus decomposition and nitrogen availability. Plant and Soil 10, 9–31. doi:10.1007/BF01343734

Bittleston, L.S., 2024. Connecting microbial community assembly and function. Current Opinion in Microbiology 80, 102512. doi:10.1016/j.mib.2024.102512

Bittleston, L.S., Freedman, Z.B., Bernardin, J.R., Grothjan, J.J., Young, E.B., Record, S., Baiser, B., Gray, S.M., 2021. Exploring Microbiome Functional Dynamics through Space and Time with Trait-Based Theory. mSystems 6. doi:10.1128/msystems.00530-21

Bohlen, P.J., Groffman, P.M., Driscoll, C.T., Fahey, T.J., Siccama, T.G., 2001. Plant-Soil-Microbial Interactions in a Northern Hardwood Forest. Ecology 82, 965–978. doi:10.2307/2679896

Burns, R.G., DeForest, J.L., Marxsen, J., Sinsabaugh, R.L., Stromberger, M.E., Wallenstein, M.D., Weintraub, M.N., Zoppini, A., 2013. Soil enzymes in a changing environment: Current knowledge and future directions. Soil Biology and Biochemistry 58, 216–234. doi:10.1016/j.soilbio.2012.11.009

Cagle, G.A., Baiser, B., Bernardin, J.R., Bittleston, L.S., Young, E.B., Gray, S.M., Freedman, Z.B., 2026. Carbon regime structures functional trait trajectories during primary succession in microorganisms. The ISME Journal 20, wrag134. doi:10.1093/ismejo/wrag134

Clemmensen, K.E., Finlay, R.D., Dahlberg, A., Stenlid, J., Wardle, D.A., Lindahl, B.D., 2015. Carbon sequestration is related to mycorrhizal fungal community shifts during long-term succession in boreal forests. New Phytologist 205, 1525–1536. doi:10.1111/nph.13208

Cline, L.C., Zak, D.R., 2015. Soil microbial communities are shaped by plant-driven changes in resource availability during secondary succession. Ecology 96, 3374–3385. doi:10.1890/15-0184.1

Cortez, J., Garnier, E., Pérez-Harguindeguy, N., Debussche, M., Gillon, D., 2007. Plant traits, litter quality and decomposition in a Mediterranean old-field succession. Plant and Soil 296, 19–34. doi:10.1007/s11104-007-9285-6

Delgado-Baquerizo, M., Reich, P.B., Khachane, A.N., Campbell, C.D., Thomas, N., Freitag, T.E., Al-Soud, W.A., Sørensen, S., Bardgett, R.D., Singh, B.K., 2017. It is elemental: soil nutrient stoichiometry drives bacterial diversity. Environmental Microbiology 19, 1176–1188. doi:10.1111/1462-2920.13642

Fahey, T.J., Hughes, J.W., 1994. Fine Root Dynamics in a Northern Hardwood Forest Ecosystem, Hubbard Brook Experimental Forest, NH. Journal of Ecology 82, 533–548. doi:10.2307/2261262

Fernandez, C.W., Kennedy, P.G., 2016. Revisiting the ‘Gadgil effect’: do interguild fungal interactions control carbon cycling in forest soils? New Phytologist 209, 1382–1394. doi:10.1111/nph.13648

Fierer, N., Bradford, M.A., Jackson, R.B., 2007. Toward an Ecological Classification of Soil Bacteria. Ecology 88, 1354–1364. doi:10.1890/05-1839

Fierer, N., Nemergut, D., Knight, R., Craine, J.M., 2010. Changes through time: integrating microorganisms into the study of succession. Research in Microbiology 161, 635–642. doi:10.1016/j.resmic.2010.06.002

Freedman, Z., Zak, D.R., 2015. Soil bacterial communities are shaped by temporal and environmental filtering: evidence from a long-term chronosequence. Environmental Microbiology 17, 3208–3218. doi:10.1111/1462-2920.12762

Gadgil, R.L., Gadgil, P.D., 1971. Mycorrhiza and Litter Decomposition. Nature 233, 133–133. doi:10.1038/233133a0

Gates, F., 1930. Aspen Association in Northern Lower Michigan. The Botanical Gazette XC. doi:10.1086/334099

Glassman, S.I., Weihe, C., Li, J., Albright, M.B.N., Looby, C.I., Martiny, A.C., Treseder, K.K., Allison, S.D., Martiny, J.B.H., 2018. Decomposition responses to climate depend on microbial community composition. Proceedings of the National Academy of Sciences 115, 11994–11999. doi:10.1073/pnas.1811269115

Goodall, T., Busi, S.B., Jones, B., Thorpe, A., Griffiths, R.I., Redhead, J., Hulmes, L., Hulmes, S., Ridding, L., Peyton, J., Pereira, G., Gweon, H.S., Read, D.S., Pywell, R., 2026. Taxonomic filtering accompanies functional expansion during long-term soil restoration. The ISME Journal 20, wrag131. doi:10.1093/ismejo/wrag131

Gough, C.M., Vogel, C.S., Harrold, K.H., George, K., Curtis, P.S., 2007. The legacy of harvest and fire on ecosystem carbon storage in a north temperate forest. Global Change Biology 13, 1935–1949. doi:10.1111/j.1365-2486.2007.01406.x

Graham, E.B., Knelman, J.E., Schindlbacher, A., Siciliano, S., Breulmann, M., Yannarell, A., Beman, J.M., Abell, G., Philippot, L., Prosser, J., Foulquier, A., Yuste, J.C., Glanville, H.C., Jones, D.L., Angel, R., Salminen, J., Newton, R.J., Bürgmann, H., Ingram, L.J., Hamer, U., Siljanen, H.M.P., Peltoniemi, K., Potthast, K., Bañeras, L., Hartmann, M., Banerjee, S., Yu, R.-Q., Nogaro, G., Richter, A., Koranda, M., Castle, S.C., Goberna, M., Song, B., Chatterjee, A., Nunes, O.C., Lopes, A.R., Cao, Y., Kaisermann, A., Hallin, S., Strickland, M.S., Garcia-Pausas, J., Barba, J., Kang, H., Isobe, K., Papaspyrou, S., Pastorelli, R., Lagomarsino, A., Lindström, E.S., Basiliko, N., Nemergut, D.R., 2016. Microbes as Engines of Ecosystem Function: When Does Community Structure Enhance Predictions of Ecosystem Processes? Frontiers in Microbiology 7. doi:10.3389/fmicb.2016.00214

Harantová, L., Mudrák, O., Kohout, P., Elhottová, D., Frouz, J., Baldrian, P., 2017. Development of microbial community during primary succession in areas degraded by mining activities. Land Degradation & Development 28, 2574–2584. doi:10.1002/ldr.2817

Ho, A., Di Lonardo, D.P., Bodelier, P.L.E., 2017. Revisiting life strategy concepts in environmental microbial ecology. FEMS Microbiology Ecology 93, fix006. doi:10.1093/femsec/fix006

Ihrmark, K., Bödeker, I.T.M., Cruz-Martinez, K., Friberg, H., Kubartova, A., Schenck, J., Strid, Y., Stenlid, J., Brandström-Durling, M., Clemmensen, K.E., Lindahl, B.D., 2012. New primers to amplify the fungal ITS2 region – evaluation by 454-sequencing of artificial and natural communities. FEMS Microbiology Ecology 82, 666–677. doi:10.1111/j.1574-6941.2012.01437.x

Insam, H., Haselwandter, K., 1989. Metabolic quotient of the soil microflora in relation to plant succession. Oecologia 79, 174–178. doi:10.1007/BF00388474

Kane, J.L., Robinson, M.C., Schartiger, R.G., Freedman, Z.B., McDonald, L.M., Skousen, J.G., Morrissey, E.M., 2022. Nutrient management and bioaugmentation interactively shape plant–microbe interactions in Miscanthus × giganteus. GCB Bioenergy 14, 1235–1249. doi:10.1111/gcbb.13000

Kardol, P., Bezemer, T.M., van der Putten, W.H., 2006. Temporal variation in plant–soil feedback controls succession. Ecology Letters 9, 1080–1088. doi:10.1111/j.1461-0248.2006.00953.x

Knops, J.M.H., Tilman, D., 2000. Dynamics of soil nictrogen and carbon accumulation for 61 years after agricultural abandonment. Ecology 81, 88–98. doi:10.1890/0012-9658(2000)081[0088:DOSNAC]2.0.CO;2

Koechli, C., Campbell, A.N., Pepe-Ranney, C., Buckley, D.H., 2019. Assessing fungal contributions to cellulose degradation in soil by using high-throughput stable isotope probing. Soil Biology and Biochemistry 130, 150–158. doi:10.1016/j.soilbio.2018.12.013

Kozich, J.J., Westcott, S.L., Baxter, N.T., Highlander, S.K., Schloss, P.D., 2013. Development of a dual-index sequencing strategy and curation pipeline for analyzing amplicon sequence data on the MiSeq Illumina sequencing platform. Applied and Environmental Microbiology 79, 5112–5120. doi:10.1128/AEM.01043-13

Kuramae, E.E., Gamper, H.A., Yergeau, E., Piceno, Y.M., Brodie, E.L., DeSantis, T.Z., Andersen, G.L., van Veen, J.A., Kowalchuk, G.A., 2010. Microbial secondary succession in a chronosequence of chalk grasslands. The ISME Journal 4, 711–715. doi:10.1038/ismej.2010.11

Kuznetsova, A., Brockhoff, P.B., Christensen, R.H.B., 2017. lmerTest Package: Tests in Linear Mixed Effects Models. Journal of Statistical Software 82, 1–26. doi:10.18637/jss.v082.i13

Kyaschenko, J., Clemmensen, K.E., Hagenbo, A., Karltun, E., Lindahl, B.D., 2017. Shift in fungal communities and associated enzyme activities along an age gradient of managed Pinus sylvestris stands. The ISME Journal 11, 863–874. doi:10.1038/ismej.2016.184

Legendre, P., Anderson, M.J., 1999. Distance-Based Redundancy Analysis: Testing Multispecies Responses in Multifactorial Ecological Experiments. Ecological Monographs 69, 1–24. doi:10.1890/0012-9615(1999)069[0001:DBRATM]2.0.CO;2

Lenth, R., 2025. emmeans: Estimated Marginal Means, aka Least Square Means. doi:doi:10.32614/CRAN.package.emmeans

Lindahl, B.D., Tunlid, A., 2015. Ectomycorrhizal fungi – potential organic matter decomposers, yet not saprotrophs. New Phytologist 205, 1443–1447. doi:10.1111/nph.13201

Lladó, S., López-Mondéjar, R., Baldrian, P., 2017. Forest Soil Bacteria: Diversity, Involvement in Ecosystem Processes, and Response to Global Change. Microbiology and Molecular Biology Reviews 81, e00063–16. doi:10.1128/MMBR.00063-16

Louca, S., Polz, M.F., Mazel, F., Albright, M.B.N., Huber, J.A., O’Connor, M.I., Ackermann, M., Hahn, A.S., Srivastava, D.S., Crowe, S.A., Doebeli, M., Parfrey, L.W., 2018. Function and functional redundancy in microbial systems. Nature Ecology & Evolution 2, 936–943. doi:10.1038/s41559-018-0519-1

Malik, A.A., Martiny, J.B.H., Brodie, E.L., Martiny, A.C., Treseder, K.K., Allison, S.D., 2020. Defining trait-based microbial strategies with consequences for soil carbon cycling under climate change. The ISME Journal 14, 1–9. doi:10.1038/s41396-019-0510-0

Malik, A.A., Puissant, J., Goodall, T., Allison, S.D., Griffiths, R.I., 2019. Soil microbial communities with greater investment in resource acquisition have lower growth yield. Soil Biology and Biochemistry 132, 36–39. doi:10.1016/j.soilbio.2019.01.025

Manzoni, S., Taylor, P., Richter, A., Porporato, A., Ågren, G.I., 2012. Environmental and stoichiometric controls on microbial carbon-use efficiency in soils. New Phytologist 196, 79–91. doi:10.1111/j.1469-8137.2012.04225.x

Martens, R., 1995. Current methods for measuring microbial biomass C in soil: Potentials and limitations. Biology and Fertility of Soils 19, 87–99. doi:10.1007/BF00336142

Martínez-García, L.B., Richardson, S.J., Tylianakis, J.M., Peltzer, D.A., Dickie, I.A., 2015. Host identity is a dominant driver of mycorrhizal fungal community composition during ecosystem development. New Phytologist 205, 1565–1576. doi:10.1111/nph.13226

Martino, E., Morin, E., Grelet, G.-A., Kuo, A., Kohler, A., Daghino, S., Barry, K.W., Cichocki, N., Clum, A., Dockter, R.B., Hainaut, M., Kuo, R.C., LaButti, K., Lindahl, B.D., Lindquist, E.A., Lipzen, A., Khouja, H.-R., Magnuson, J., Murat, C., Ohm, R.A., Singer, S.W., Spatafora, J.W., Wang, M., Veneault-Fourrey, C., Henrissat, B., Grigoriev, I.V., Martin, F.M., Perotto, S., 2018. Comparative genomics and transcriptomics depict ericoid mycorrhizal fungi as versatile saprotrophs and plant mutualists. New Phytologist 217, 1213–1229. doi:10.1111/nph.14974

Martiny, A.C., Treseder, K., Pusch, G., 2013. Phylogenetic conservatism of functional traits in microorganisms. The ISME Journal 7, 830–838. doi:10.1038/ismej.2012.160

Martiny, J.B.H., Jones, S.E., Lennon, J.T., Martiny, A.C., 2015. Microbiomes in light of traits: A phylogenetic perspective. Science 350, aac9323. doi:10.1126/science.aac9323

McLaren, M.R., Callahan, B.J., 2021. Silva 138.1 prokaryotic SSU taxonomic training data formatted for DADA2. doi:10.5281/zenodo.4587955

McMurdie, P.J., Holmes, S., 2013. phyloseq: An R Package for Reproducible Interactive Analysis and Graphics of Microbiome Census Data. PLOS ONE 8, e61217. doi:10.1371/journal.pone.0061217

Montagna, M., Berruti, A., Bianciotto, V., Cremonesi, P., Giannico, R., Gusmeroli, F., Lumini, E., Pierce, S., Pizzi, F., Turri, F., Gandini, G., 2018. Differential biodiversity responses between kingdoms (plants, fungi, bacteria and metazoa) along an Alpine succession gradient. Molecular Ecology 27, 3671–3685. doi:10.1111/mec.14817

Morrissey, E.M., Mau, R.L., Schwartz, E., Caporaso, J.G., Dijkstra, P., van Gestel, N., Koch, B.J., Liu, C.M., Hayer, M., McHugh, T.A., Marks, J.C., Price, L.B., Hungate, B.A., 2016a. Phylogenetic organization of bacterial activity. The ISME Journal 10, 2336–2340. doi:10.1038/ismej.2016.28

Morrissey, E.M., Mau, R.L., Schwartz, E., Caporaso, J.G., Dijkstra, P., Van Gestel, N., Koch, B.J., Liu, C.M., Hayer, M., McHugh, T.A., Marks, J.C., Price, L.B., Hungate, B.A., 2016b. Phylogenetic organization of bacterial activity. The ISME Journal 10, 2336–2340. doi:10.1038/ismej.2016.28

Muhammad, W., Yu, X., Wu, J., Yang, X., Mo, Y., Luo, Q., Feng, L., Pu, X., Zhou, W., Song, L., Lu, H., He, X., 2026. A global meta-analysis reveals coupled biogeochemical and microbial successional trajectories in forest soils. Forest Ecosystems 16, 100442. doi:10.1016/j.fecs.2026.100442

Nash, J.M., Vadeboncoeur, M.A., McGee, G.G., Woodall, C.W., Yanai, R.D., 2024. Biomass accumulation in trees and downed wood in northern hardwood forests: Repeated measures of a successional chronosequence in New Hampshire, USA. Canadian Journal of Forest Research 54, 431–446. doi:10.1139/cjfr-2023-0060

Nave, L.E., Gough, C.M., Clay, C., Santos, F., Atkins, J.W., Benjamins-Carey, S.E., Bohrer, G., Castillo, B.T., Fahey, R.T., Hardiman, B.S., Hofmeister, K.L., Ivanov, V.Y., Kalejs, J., Matheny, A.M., Menna, A.C., Nadelhoffer, K.J., Propson, B.E., Schubel, A.T., Tallant, J.M., 2025. Carbon cycling across ecosystem succession in a north temperate forest: Controls and management implications. Ecological Applications 35, e70001. doi:10.1002/eap.70001

Naziębło, A., Pytlak, A., Furtak, A., Dobrzyński, J., 2026. Advances and Hotspots in Research on Verrucomicrobiota: Focus on Agroecosystems. Microbial Ecology 89, 1. doi:10.1007/s00248-025-02657-3

Oksanen, J., Simpson, G.L., Blanchet, F.G., Kindt, R., Legendre, P., Minchin, P.R., O’Hara, R.B., Solymos, P., Stevens, M.H.H., Szoecs, E., Wagner, H., Barbour, M., Bedward, M., Bengtsson, H., Bolker, B., Borcard, D., Borman, T., Carvalho, G., Chirico, M., Caceres, M.D., Durand, S., Evangelista, H.B.A., FitzJohn, R., Friendly, M., Furneaux, B., Hannigan, G., Heida, I., Hill, M.O., Lahti, L., Martino, C., McGlinn, D., Ouellette, M.-H., Cunha, E.R., Smith, T., Stier, A., Braak, C.J.F.T., Weedon, J., 2026. vegan: Community Ecology Package.

Papp, K., Hungate, B.A., Schwartz, E., 2020. Glucose triggers strong taxon-specific responses in microbial growth and activity: insights from DNA and RNA qSIP. Ecology 101, e02887. doi:10.1002/ecy.2887

Pielou, E.C., 1966. The measurement of diversity in different types of biological collections. Journal of Theoretical Biology 13, 131–144. doi:10.1016/0022-5193(66)90013-0

Pold, G., Domeignoz-Horta, L.A., Morrison, E.W., Frey, S.D., Sistla, S.A., DeAngelis, K.M., 2020. Carbon Use Efficiency and Its Temperature Sensitivity Covary in Soil Bacteria. mBio 11. doi:10.1128/mbio.02293-19

Prescott, C.E., Grayston, S.J., 2013. Tree species influence on microbial communities in litter and soil: Current knowledge and research needs. Forest Ecology and Management 309, 19–27. doi:10.1016/j.foreco.2013.02.034

Purahong, W., Wubet, T., Lentendu, G., Schloter, M., Pecyna, M.J., Kapturska, D., Hofrichter, M., Krüger, D., Buscot, F., 2016. Life in leaf litter: novel insights into community dynamics of bacteria and fungi during litter decomposition. Molecular Ecology 25, 4059–4074. doi:10.1111/mec.13739

R Core Team, 2025. R: A language and environment for statistical computing.

Ramin, K.I., Allison, S.D., 2019. Bacterial Tradeoffs in Growth Rate and Extracellular Enzymes. Frontiers in Microbiology 10. doi:10.3389/fmicb.2019.02956

Ranheim Sveen, T., Viketoft, M., Bengtsson, J., Lejoly, J., Buegger, F., Pritsch, K., Strengbom, J., Fritscher, J., Hildebrand, F., Osburn, E., Hannula, E., Bahram, M., 2025. Functional diversity of soil microbial communities increases with ecosystem development. doi:10.1101/2025.02.05.636575

Rocca, J.D., Hall, E.K., Lennon, J.T., Evans, S.E., Waldrop, M.P., Cotner, J.B., Nemergut, D.R., Graham, E.B., Wallenstein, M.D., 2015. Relationships between protein-encoding gene abundance and corresponding process are commonly assumed yet rarely observed. The ISME Journal 9, 1693–1699. doi:10.1038/ismej.2014.252

Saiya-Cork, K.R., Sinsabaugh, R.L., Zak, D.R., 2002. The effects of long term nitrogen deposition on extracellular enzyme activity in an Acer saccharum forest soil. Soil Biology and Biochemistry 34, 1309–1315. doi:10.1016/S0038-0717(02)00074-3

Sato, H., 2024. The evolution of ectomycorrhizal symbiosis in the Late Cretaceous is a key driver of explosive diversification in Agaricomycetes. New Phytologist 241, 444–460. doi:10.1111/nph.19055

Schimel, J., 2023. Modeling ecosystem-scale carbon dynamics in soil: The microbial dimension. Soil Biology and Biochemistry 178, 108948. doi:10.1016/j.soilbio.2023.108948

Schimel, J., Schaeffer, S.M., 2012. Microbial control over carbon cycling in soil. Frontiers in Microbiology 3. doi:10.3389/fmicb.2012.00348

Schneider, T., Keiblinger, K.M., Schmid, E., Sterflinger-Gleixner, K., Ellersdorfer, G., Roschitzki, B., Richter, A., Eberl, L., Zechmeister-Boltenstern, S., Riedel, K., 2012. Who is who in litter decomposition? Metaproteomics reveals major microbial players and their biogeochemical functions. The ISME Journal 6, 1749–1762. doi:10.1038/ismej.2012.11

Shade, A., Gregory Caporaso, J., Handelsman, J., Knight, R., Fierer, N., 2013. A meta-analysis of changes in bacterial and archaeal communities with time. The ISME Journal 7, 1493–1506. doi:10.1038/ismej.2013.54

Shannon, C.E., 1948. A mathematical theory of communication. The Bell System Technical Journal 27, 379–423. doi:10.1002/j.1538-7305.1948.tb01338.x

Shao, P., Liang, C., Rubert-Nason, K., Li, X., Xie, H., Bao, X., 2019. Secondary successional forests undergo tightly-coupled changes in soil microbial community structure and soil organic matter. Soil Biology and Biochemistry 128, 56–65. doi:10.1016/j.soilbio.2018.10.004

Sinsabaugh, R.L., Manzoni, S., Moorhead, D.L., Richter, A., 2013. Carbon use efficiency of microbial communities: stoichiometry, methodology and modelling. Ecology Letters 16, 930–939. doi:10.1111/ele.12113

Stone, B.W.G., Dijkstra, P., Finley, B.K., Fitzpatrick, R., Foley, M.M., Hayer, M., Hofmockel, K.S., Koch, B.J., Li, J., Liu, X.J.A., Martinez, A., Mau, R.L., Marks, J., MonsaintQueeney, V., Morrissey, E.M., Propster, J., Pett-Ridge, J., Purcell, A.M., Schwartz, E., Hungate, B.A., 2023. Life history strategies among soil bacteria—dichotomy for few, continuum for many. The ISME Journal 17, 611–619. doi:10.1038/s41396-022-01354-0

Štursová, M., Žifčáková, L., Leigh, M.B., Burgess, R., Baldrian, P., 2012. Cellulose utilization in forest litter and soil: identification of bacterial and fungal decomposers. FEMS Microbiology Ecology 80, 735–746. doi:10.1111/j.1574-6941.2012.01343.x

Tao, F., Huang, Y., Hungate, B.A., Manzoni, S., Frey, S.D., Schmidt, M.W.I., Reichstein, M., Carvalhais, N., Ciais, P., Jiang, L., Lehmann, J., Wang, Y.-P., Houlton, B.Z., Ahrens, B., Mishra, U., Hugelius, G., Hocking, T.D., Lu, X., Shi, Z., Viatkin, K., Vargas, R., Yigini, Y., Omuto, C., Malik, A.A., Peralta, G., Cuevas-Corona, R., Di Paolo, L.E., Luotto, I., Liao, C., Liang, Y.-S., Saynes, V.S., Huang, X., Luo, Y., 2023. Microbial carbon use efficiency promotes global soil carbon storage. Nature 618, 981–985. doi:10.1038/s41586-023-06042-3

Tilman, D., 1985. The Resource-Ratio Hypothesis of Plant Succession. The American Naturalist 125, 827–852. doi:10.1086/284382

Turner, S., Pryer, K.M., Miao, V.P., Palmer, J.D., 1999. Investigating deep phylogenetic relationships among cyanobacteria and plastids by small subunit rRNA sequence analysis. The Journal of Eukaryotic Microbiology 46, 327–338. doi:10.1111/j.1550-7408.1999.tb04612.x

Vance, E.D., Brookes, P.C., Jenkinson, D.S., 1987. An extraction method for measuring soil microbial biomass C. Soil Biology and Biochemistry 19, 703–707. doi:10.1016/0038-0717(87)90052-6

Veen, G.F. (Ciska), ten Hooven, F.C., Weser, C., Hannula, S.E., 2021. Steering the soil microbiome by repeated litter addition. Journal of Ecology 109, 2499–2513. doi:10.1111/1365-2745.13662

Wales, S.B., Kreider, M.R., Atkins, J., Hulshof, C.M., Fahey, R.T., Nave, L.E., Nadelhoffer, K.J., Gough, C.M., 2020. Stand age, disturbance history and the temporal stability of forest production. Forest Ecology and Management 460, 117865. doi:10.1016/j.foreco.2020.117865

Walker, L.R., Wardle, D.A., Bardgett, R.D., Clarkson, B.D., 2010. The use of chronosequences in studies of ecological succession and soil development. Journal of Ecology 98, 725–736. doi:10.1111/j.1365-2745.2010.01664.x

Wang, M., Shao, Y., Zhang, W., Yu, B., Shen, Z., Fan, Z., Zu, W., Dai, G., Fu, S., 2025. Secondary succession increases diversity and network complexity of soil microbial communities in subtropical and temperate forests. CATENA 249, 108662. doi:10.1016/j.catena.2024.108662

Wang, W., Zhang, Q., Sun, X., Chen, D., Insam, H., Koide, R.T., Zhang, S., 2020. Effects of mixed-species litter on bacterial and fungal lignocellulose degradation functions during litter decomposition. Soil Biology and Biochemistry 141, 107690. doi:10.1016/j.soilbio.2019.107690

Whalen, E.D., Grandy, A.S., Sokol, N.W., Keiluweit, M., Ernakovich, J., Smith, R.G., Frey, S.D., 2022. Clarifying the evidence for microbial- and plant-derived soil organic matter, and the path toward a more quantitative understanding. Global Change Biology 28, 7167–7185. doi:10.1111/gcb.16413

White, D.L., Haines, B.L., Boring, L.R., 1988. Litter decomposition in southern Appalachian black locust and pine–hardwood stands: litter quality and nitrogen dynamics. Canadian Journal of Forest Research 18, 54–63. doi:10.1139/x88-009

White, T.J., Bruns, T.D., Lee, S.B., Taylor, J.W., 1990. Amplification and direct sequencing of fungal ribosomal RNA Genes for phylogenetics, in: PCR: A Guide to Methods and Applications, Eds. Innis, Gelfand, Sninsky & White. Academic Press, pp. 315–322.

Wickham, H., 2016. ggplot2: Elegant Graphics for Data Analysis.

Wieder, W.R., Bonan, G.B., Allison, S.D., 2013. Global soil carbon projections are improved by modelling microbial processes. Nature Climate Change 3, 909–912. doi:10.1038/nclimate1951

Wu, H., Cui, H., Fu, C., Li, R., Qi, F., Liu, Z., Yang, G., Xiao, K., Qiao, M., 2024. Unveiling the crucial role of soil microorganisms in carbon cycling: A review. Science of The Total Environment 909, 168627. doi:10.1016/j.scitotenv.2023.168627

Yan, B., Sun, L., Li, J., Liang, C., Wei, F., Xue, S., Wang, G., 2020. Change in composition and potential functional genes of soil bacterial and fungal communities with secondary succession in Quercus liaotungensis forests of the Loess Plateau, western China. Geoderma 364, 114199. doi:10.1016/j.geoderma.2020.114199

Young, A.R., Innusa, B.N., Biché, R., Yanai, R.D., 2024. Exploring Effects of Nutrient Availability, Species Composition, Stand Age, and Mesofaunal Exclusion on Leaf Litter Decomposition in Northern Hardwood Forests. Forests 15, 1911. doi:10.3390/f15111911

Zak, D.R., Grigal, D.F., Gleeson, S., Tilman, D., 1990. Carbon and nitrogen cycling during old-field succession: Constraints on plant and microbial biomass. Biogeochemistry 11, 111–129. doi:10.1007/BF00002062

Zhong, Y., Yan, W., Wang, R., Wang, W., Shangguan, Z., 2018. Decreased occurrence of carbon cycle functions in microbial communities along with long-term secondary succession.Soil Biology and Biochemistry 123, 207–217. doi:10.1016/j.soilbio.2018.05.017

Zhou, Z., Wang, C., Jiang, L., Luo, Y., 2017. Trends in soil microbial communities during secondary succession. Soil Biology and Biochemistry 115, 92–99. doi:10.1016/j.soilbio.2017.08.014

