## Supplemental tables and figures for "Disentangling the relationship between microbial taxonomic and functional succession in an 87-year post-fire forest chronosequence"

**Supplemental Materials**

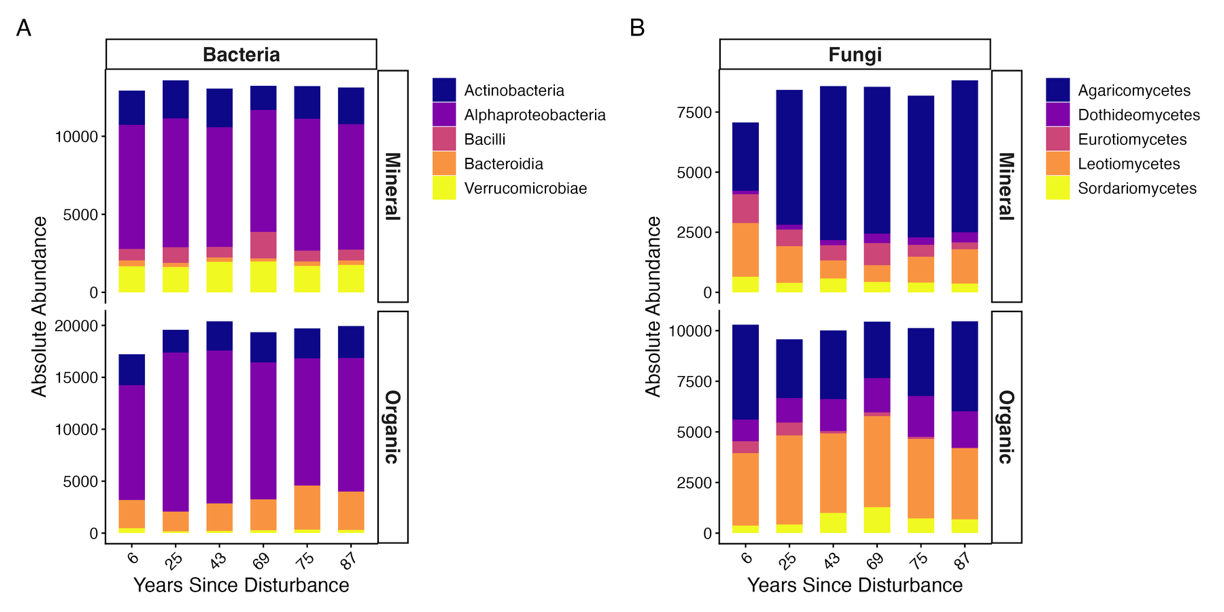

Supplemental Figure 1. The absolute abundance of bacterial taxa (A) and fungal taxa (B) at the class level by horizon.

Supplemental Table 1. Bacterial α-diversity by YSD and soil horizon, reported as mean ± SD.

|  | YSD | n | Observed ASVs | Shannon diversity | Pielou's evenness |
| --- | --- | --- | --- | --- | --- |
| Organic |  |  |  |  |  |
|  | 6 | 4 | 303.5 ± 66.2 | 5.12 ± 0.19 | 0.898 ± 0.006 |
|  | 25 | 4 | 254.2 ± 29.3 | 4.94 ± 0.16 | 0.892 ± 0.012 |
|  | 43 | 4 | 245.0 ± 18.2 | 4.87 ± 0.10 | 0.886 ± 0.008 |
|  | 69 | 4 | 286.2 ± 63.2 | 5.05 ± 0.24 | 0.896 ± 0.010 |
|  | 75 | 4 | 257.2 ± 52.2 | 4.92 ± 0.20 | 0.888 ± 0.013 |
|  | 87 | 4 | 261.0 ± 14.8 | 4.95 ± 0.06 | 0.891 ± 0.004 |
| Mineral |  |  |  |  |  |
|  | 6 | 4 | 230.5 ± 68.1 | 4.72 ± 0.35 | 0.873 ± 0.012 |
|  | 25 | 4 | 287.0 ± 64.1 | 4.93 ± 0.18 | 0.875 ± 0.011 |
|  | 43 | 4 | 263.5 ± 52.4 | 4.88 ± 0.23 | 0.877 ± 0.009 |
|  | 69 | 4 | 278.2 ± 22.4 | 4.95 ± 0.09 | 0.880 ± 0.010 |
|  | 75 | 4 | 255.0 ± 66.9 | 4.79 ± 0.31 | 0.867 ± 0.015 |
|  | 87 | 4 | 255.0 ± 20.3 | 4.81 ± 0.16 | 0.869 ± 0.023 |

Supplemental Table 2. Fungal α-diversity metrics by YSD and soil horizon, reported as mean ± SD.

|  | YSD | n | Observed ASVs | Shannon diversity | Pielou's evenness |
| --- | --- | --- | --- | --- | --- |
| Organic |  |  |  |  |  |
|  | 6 | 4 | 204.9 ± 66.2 | 4.54 ± 0.19 | 0.858 ± 0.006 |
|  | 25 | 4 | 207.9 ± 29.3 | 4.53 ± 0.16 | 0.853 ± 0.012 |
|  | 43 | 4 | 201.0 ± 18.2 | 4.38 ± 0.10 | 0.834 ± 0.008 |
|  | 69 | 4 | 236.3 ± 63.2 | 4.65 ± 0.24 | 0.856 ± 0.010 |
|  | 75 | 4 | 212.5 ± 52.2 | 4.59 ± 0.20 | 0.859 ± 0.013 |
|  | 87 | 4 | 205.4 ± 14.8 | 4.45 ± 0.06 | 0.845 ± 0.004 |
| Mineral |  |  |  |  |  |
|  | 6 | 4 | 205.6 ± 68.1 | 4.32 ± 0.35 | 0.816 ± 0.012 |
|  | 25 | 4 | 222.0 ± 64.1 | 4.32 ± 0.18 | 0.807 ± 0.011 |
|  | 43 | 4 | 142.4 ± 52.4 | 3.50 ± 0.23 | 0.710 ± 0.009 |
|  | 69 | 4 | 148.6 ± 22.4 | 3.55 ± 0.09 | 0.714 ± 0.010 |
|  | 75 | 4 | 170.4 ± 66.9 | 4.05 ± 0.31 | 0.796 ± 0.015 |
|  | 87 | 4 | 179.7 ± 20.3 | 4.14 ± 0.16 | 0.802 ± 0.023 |

Supplemental Table 3. Pariwise PerMANOVA to compare differences in bacterial community structure between time points and horizon. To account for multiple comparisons across years, p-values were adjusted using the Benjamini-Hochberg procedure.

|  | YSD vs YSD | Df | Sums of sqs | F Model | R^2^ | *p value* | *p adjusted* |
| --- | --- | --- | --- | --- | --- | --- | --- |
| Organic | |  |  |  |  |  |  |
|  | 87 vs 75 | 1 | 0.176 | 0.964 | 0.138 | 0.51 | 0.510 |
|  | 87 vs 69 | 1 | 0.229 | 1.334 | 0.182 | 0.09 | 0.101 |
|  | 87 vs 43 | 1 | 0.241 | 1.293 | 0.177 | 0.058 | 0.097 |
|  | 87 vs 25 | 1 | 0.438 | 2.057 | 0.255 | 0.047 | 0.097 |
|  | 87 vs 6 | 1 | 0.567 | 2.771 | 0.316 | 0.033 | 0.097 |
|  | 75 vs 69 | 1 | 0.251 | 1.410 | 0.190 | 0.088 | 0.101 |
|  | 75 vs 43 | 1 | 0.248 | 1.289 | 0.177 | 0.058 | 0.097 |
|  | 75 vs 25 | 1 | 0.431 | 1.970 | 0.247 | 0.022 | 0.097 |
|  | 75 vs 6 | 1 | 0.561 | 2.660 | 0.307 | 0.026 | 0.097 |
|  | 69 vs 43 | 1 | 0.237 | 1.307 | 0.179 | 0.08 | 0.101 |
|  | 69 vs 25 | 1 | 0.292 | 1.404 | 0.190 | 0.094 | 0.101 |
|  | 69 vs 6 | 1 | 0.523 | 2.616 | 0.304 | 0.025 | 0.097 |
|  | 43 vs 25 | 1 | 0.339 | 1.524 | 0.203 | 0.092 | 0.101 |
|  | 43 vs 6 | 1 | 0.581 | 2.708 | 0.311 | 0.03 | 0.097 |
|  | 25 vs 6 | 1 | 0.467 | 1.938 | 0.244 | 0.04 | 0.097 |
| Mineral | |  |  |  |  |  |  |
|  | 87 vs 75 | 1 | 0.103 | 0.852 | 0.124 | 0.772 | 0.772 |
|  | 87 vs 69 | 1 | 0.160 | 1.379 | 0.187 | 0.03 | 0.182 |
|  | 87 vs 43 | 1 | 0.133 | 1.050 | 0.149 | 0.333 | 0.384 |
|  | 87 vs 25 | 1 | 0.149 | 1.104 | 0.155 | 0.242 | 0.346 |
|  | 87 vs 6 | 1 | 0.195 | 1.416 | 0.191 | 0.07 | 0.182 |
|  | 75 vs 69 | 1 | 0.175 | 1.417 | 0.191 | 0.086 | 0.182 |
|  | 75 vs 43 | 1 | 0.149 | 1.105 | 0.155 | 0.292 | 0.365 |
|  | 75 vs 25 | 1 | 0.150 | 1.048 | 0.149 | 0.254 | 0.346 |
|  | 75 vs 6 | 1 | 0.181 | 1.249 | 0.172 | 0.132 | 0.220 |
|  | 69 vs 43 | 1 | 0.172 | 1.333 | 0.182 | 0.048 | 0.182 |
|  | 69 vs 25 | 1 | 0.176 | 1.280 | 0.176 | 0.097 | 0.182 |
|  | 69 vs 6 | 1 | 0.247 | 1.769 | 0.228 | 0.024 | 0.182 |
|  | 43 vs 25 | 1 | 0.149 | 1.000 | 0.143 | 0.552 | 0.591 |
|  | 43 vs 6 | 1 | 0.210 | 1.387 | 0.188 | 0.081 | 0.182 |
|  | 25 vs 6 | 1 | 0.210 | 1.318 | 0.180 | 0.082 | 0.182 |

Supplemental Table 4. Pairwise PerMANOVA to compare differences in fungal community structure between time points and horizon. To account for multiple comparisons across years, p-values were adjusted using the Benjamini-Hochberg procedure.

|  | YSD vs YSD | Df | Sum of sqs | F | R^2^ | *p* value | *p* adjusted |
| --- | --- | --- | --- | --- | --- | --- | --- |
| Organic | |  |  |  |  |  |  |
|  | 87 vs 75 | 1 | 0.219 | 1.308 | 0.179 | 0.139 | 0.149 |
|  | 87 vs 69 | 1 | 0.542 | 3.038 | 0.336 | 0.031 | 0.053 |
|  | 87 vs 43 | 1 | 0.240 | 1.200 | 0.167 | 0.319 | 0.319 |
|  | 87 vs 25 | 1 | 0.608 | 2.622 | 0.304 | 0.064 | 0.087 |
|  | 87 vs 6 | 1 | 1.103 | 4.781 | 0.443 | 0.024 | 0.053 |
|  | 75 vs 69 | 1 | 0.409 | 2.936 | 0.329 | 0.03 | 0.053 |
|  | 75 vs 43 | 1 | 0.300 | 1.862 | 0.237 | 0.079 | 0.099 |
|  | 75 vs 25 | 1 | 0.624 | 3.232 | 0.350 | 0.04 | 0.060 |
|  | 75 vs 6 | 1 | 1.215 | 6.341 | 0.514 | 0.028 | 0.053 |
|  | 69 vs 43 | 1 | 0.454 | 2.639 | 0.305 | 0.03 | 0.053 |
|  | 69 vs 25 | 1 | 0.471 | 2.314 | 0.278 | 0.032 | 0.053 |
|  | 69 vs 6 | 1 | 0.906 | 4.479 | 0.427 | 0.032 | 0.053 |
|  | 43 vs 25 | 1 | 0.457 | 2.025 | 0.252 | 0.092 | 0.106 |
|  | 43 vs 6 | 1 | 1.092 | 4.876 | 0.448 | 0.032 | 0.053 |
|  | 25 vs 6 | 1 | 0.751 | 2.936 | 0.329 | 0.029 | 0.053 |
| Mineral | |  |  |  |  |  |  |
|  | 87 vs 75 | 1 | 0.327 | 1.435 | 0.193 | 0.127 | 0.173 |
|  | 87 vs 69 | 1 | 0.603 | 3.513 | 0.369 | 0.031 | 0.085 |
|  | 87 vs 43 | 1 | 0.328 | 1.545 | 0.205 | 0.057 | 0.097 |
|  | 87 vs 25 | 1 | 0.339 | 1.172 | 0.163 | 0.24 | 0.277 |
|  | 87 vs 6 | 1 | 0.587 | 2.485 | 0.293 | 0.022 | 0.085 |
|  | 75 vs 69 | 1 | 0.329 | 1.980 | 0.248 | 0.02 | 0.085 |
|  | 75 vs 43 | 1 | 0.301 | 1.455 | 0.195 | 0.118 | 0.173 |
|  | 75 vs 25 | 1 | 0.265 | 0.935 | 0.135 | 0.615 | 0.615 |
|  | 75 vs 6 | 1 | 0.483 | 2.093 | 0.259 | 0.041 | 0.088 |
|  | 69 vs 43 | 1 | 0.235 | 1.555 | 0.206 | 0.168 | 0.210 |
|  | 69 vs 25 | 1 | 0.456 | 2.001 | 0.250 | 0.027 | 0.085 |
|  | 69 vs 6 | 1 | 0.660 | 3.773 | 0.386 | 0.03 | 0.085 |
|  | 43 vs 25 | 1 | 0.282 | 1.051 | 0.149 | 0.308 | 0.330 |
|  | 43 vs 6 | 1 | 0.615 | 2.850 | 0.322 | 0.034 | 0.085 |
|  | 25 vs 6 | 1 | 0.441 | 1.508 | 0.201 | 0.058 | 0.097 |
